# Exploring Action Words as a control strategy for Brain-Computer Interfaces (BCIs): Electrophysiological, Decoding and Usability Benchmarking Against Motor Imagery and Motor Observation

**DOI:** 10.64898/2026.12.14.774081

**Authors:** Jaime A. Riascos-Salas, Jaison Pascuaza, Hernan Villota, Claudia Gianelli, Martin H. Fischer

## Abstract

Motor imagery (MI) is the standard paradigm for controlling Brain-Computer Interfaces (BCIs), but it is cognitively demanding and unreliable. Drawing on embodied-cognition accounts, we asked whether processing Action Words (AW) constitutes a valid control alternative. Twenty-nine right-handed adults completed motor imagery of hand or leg movement, reading and mentally rehearsing arm- and leg-related action words, and motor observation (MO) of first-person action videos. We compared these paradigms using event-related spectral perturbations, spectral parameterisation, movement-related potentials, offline and online single-trial classification, subjective workload assessment, and visual imagery and usability questionnaires. All three paradigms elicited sensorimotor mu/beta desynchronisation, ordered MO *>* MI *>* AW. Spectral parameterisation localised the paradigm difference to the periodic domain: the aperiodic 1*/f* exponent and offset did not differ across conditions, whereas MI showed greater mu peak power than AW. Evoked responses to AW and MI were statistically indistinguishable at every electrode and latency, and both differed from the visually driven MO response. Benchmarked against participant-specific adjusted chance levels, only MO reliably exceeded chance for task detection, MI reached but did not surpass it, and AW fell short; the effector (arm vs. leg) was not decodable in any paradigm. One important advantage of AW and MO is that decoders generalised to entirely unseen stimuli as well as to trained stimuli. Conversely, AW imposed markedly lower workload than MI, which participants rated the most difficult and demanding condition. This finding is aligned with the mental strategy employed for each paradigm, where MI mu desynchronisation scaled with kinaesthetic imagery vividness, while AW engagement was independent of imagery ability. Action Words therefore constitute a genuine, intuitive and low-effort embodied-semantic paradigm, but currently a weaker single-trial decoder than motor imagery or observation, making them a promising complementary BCI control strategy.

## Introduction

Brain-Computer Interfaces (BCIs) provide a direct communication and control channel between the human brain and external devices, bypassing traditional neuromuscular pathways [1]. This technology holds immense promise for restoring motor function in individuals with paralysis, enabling communication for those with locked-in syndrome, and facilitating novel human-computer interactions [2]. One essential aspect of creating such an interface is understanding how brain signals are produced to facilitate the decoding of the user’s intentions. Traditionally, based on the nature of the user’s control over these signals, BCI systems are classified as passive, active, or reactive [3]. A passive BCI employs signals that arise implicitly without voluntary control, fundamentally serving to assess cognitive or mental states and enhance human-computer interaction. For instance, Protzak and colleagues [4] applied a passive BCI architecture to enhance a Gaze-Based Human-Machine Interface using event-related potentials (ERPs).

Conversely, active BCIs utilize self-induced, voluntary brain activity, predominantly sensorimotor rhythms, which users must actively learn to modulate. As an example, Chae et al. [5] utilized mu or beta oscillations elicited by the imagery of foot and hand movements to control a humanoid robot. Finally, a reactive BCI relies on neural signals modulated by the brain’s reaction to distinct external stimuli. For instance, Yun et al. [6] used the visual P300 wave for real-time guidance of a humanoid robot.

Within active BCI paradigms, Motor Imagery (MI) is the most widely adopted approach to decode motor mental states. It involves the mental simulation of a movement without motor execution. This cognitive rehearsal elicits distinct somatotopic patterns, particularly over primary sensory and motor areas of the brain [7]. MI-based BCIs have been extensively explored in clinical neurorehabilitation and assistive technologies [8]. Real-world application of MI-BCIs with wearable and easy-to-use acquisition systems has enabled the decoding of motor patterns with fewer channels than the regular 32/64 EEG layout [9]. Studies using 14 [10], 13 [11], 6 [12], 4 [13], 3 [14] and even one single channel [15] show that MI-BCI solutions can today provide personalized MI decoding with just a few channels.

Despite its prominence, MI can be remarkably difficult for certain users to master, resulting in high inter-subject performance variability, a phenomenon often termed BCI illiteracy [16, 17]. Historically, this high variability has been tackled by optimizing signal processing and machine learning algorithms [18, 19]. User-centric approaches induce engagement and motivation through positive-biased feedback, thereby promoting stronger and more stable motor-imagery patterns by displaying classification performance that is better than the real classifier’s raw output [20, 21].

As a workaround, alternative paradigms such as Motor Observation (MO) have been introduced to induce robust SMR modulation without intensive user training [22]. In practice, MO-BCIs leverage continuous, realistic visual feedback (e.g., videos of moving limbs) to engage the mirror neuron system, triggering a naturalistic movement imitation pattern [23]. However, because MO inherently relies on continuous visual attention, it may not be suitable for complex or visually demanding real-world environments. Exploring alternative intrinsic paradigms capable of evoking comparable motor patterns without relying on visual cues is therefore of primary importance.

Overcoming these environmental and training constraints to create seamless, easily decodable brain states remains a core challenge in the field [24]. In this context, the framework of Embodied Cognition offers a promising theoretical foundation. Embodied cognition posits that higher-level cognitive processes, including language comprehension, are fundamentally grounded in the user’s sensorimotor experiences and bodily interactions with the environment [25, 26]. This perspective implies that processing action-related language directly recruits the neural substrates associated with physical motor execution. Specifically, Action Words (AW)—verbs denoting explicit physical acts (e.g., “kick”, “grasp”, “throw”)—have been shown to trigger rapid, automatic motor resonance along the primary motor and premotor cortices in a somatotopic fashion, mirroring the exact effectors implied by the text [27, 28]. This semantic-to-motor mapping provides a unique, alternative path for non-visual and non-rehearsal BCI paradigms.

Simultaneously, Direct-Speech Brain-Computer Interfaces (DS-BCIs) have emerged as an intuitive control paradigm, enabling users to translate imagined or covert speech directly into commands [29]. Traditional covert speech and silent reading paradigms focus primarily on decoding fine-grained linguistic units such as vowels, phonemes, or syllables by targeting localized articulatory and auditory networks within Broca’s and Wernicke’s areas [30]. However, classification accuracy for these discrete units is often limited (e.g., 63% for pairwise vowel classification in [30]), leading researchers to explore broader semantic categorization to enhance feature discriminability. Because the semantic comprehension of an action verb automatically recruits the motor strip and facilitates cognitive tasks related to arms and legs [27] (although with opposite views from behavioral [31] and TMS findings [32], but see [33] for a good review of Embodied Semantics and [34] for a consensus paper on motor and perceptual processes involved in language processing), AW decoding could represent a paradigm shift in the BCI domain by explicitly uniting language processing and motor imagery through embodied mechanisms.

Thus, we hypothesize that AW decoding acts as a bridge: it evokes distinct event-related desynchronization (ERD) at the sensorimotor areas in mu and beta bands [28], while simultaneously augmenting this feature space with the semantic activation patterns characteristic of language understanding [35]. By exploiting this motor-language synergy, covert verb reading might generate cleaner spatial patterns and highly distinct feature distributions, with more intuitive and easy-to-use stimuli, facilitating class separation and potentially outperforming traditional, highly variable motor imagery paradigms. We now review these relevant background studies to motivate the present experiment.

### Functional Equivalence of Motor Imagery and Motor Observation

Motor imagery (MI) and motor observation (MO) are grounded in the functional equivalence hypothesis, which posits that simulating or observing an action cognitively recruits overlapping neural networks such as the supplementary motor area, premotor cortex, and primary motor cortex in a manner remarkably similar to actual action execution [36, 37]. In the frequency domain, these cognitive-motor states are characterized by event-related desynchronization (ERD) and synchronization (ERS) in the alpha/mu (8–13 Hz) and beta (15–30 Hz) bands over sensorimotor areas (central electrode sites C3, Cz, C4) [38, 39]. While both MI and MO engage sensorimotor rhythms, their specific electrophysiological and temporal signatures differ, based on the cognitive load, visual processing, and perspective required by the task.

#### Spatiotemporal and Spectral Signatures of Motor States

To understand how these modalities diverge despite their shared neural architecture, Chaisaen and colleagues [40] evaluated MO as an independent state for BCI decoding alongside MI and execution. By presenting video stimuli of lower-limb transitions (standing and sitting) and employing a Filter Bank Common Spatial Pattern + Support Vector Machine pipeline, they successfully discriminated MO from MI states with offline accuracies reaching 82.73%. This result demonstrates the viability of hybrid MO-MI architectures for exoskeleton control. Expanding on this comparison within real-world dynamic behaviors, Mustile et al. [41] investigated the neural correlates of naturalistic walking. They observed that both actual walking and MI share a similar beta rebound (ERS) at the end of the action, indicating a shared resetting or inhibition of motor processes. But MI uniquely elicited a more distributed beta activity pattern at the beginning of the task. This distinct spatial spread reflects the additional cortical resources required to initiate and sustain a deliberate mental simulation without an overt motor output.

Building on this need to map the distinct spectral profiles of various motor states, the present study directly contrasts the temporal and oscillatory dynamics of MO and MI, further integrating them with semantic processing of AW to evaluate how effector-specific neural signatures and classification performances (arms versus legs) differ across the embodied cognition continuum.

#### The Role of Perspective and Feedback in Modulating Motor Resonance

The efficacy of motor paradigms for BCI use is heavily modulated by how the action is perceived or imagined by the user. Neuper et al. [42] demonstrated that the cognitive strategy used during MI fundamentally alters the neural signature: kinesthetic motor imagery (the first-person feeling of the movement) produced a clear, localized ERD over the sensorimotor hand area and yielded much higher single-trial BCI classification accuracies (67%) than visual-motor imagery (a third-person visualization of the movement), which lacked a defined spatial pattern. This crucial role of the first-person perspective extends to motor observation as well. Angelini et al. [23] assessed the reactivity of mu rhythm subcomponents to various visual perspectives, revealing that observing actions from a first-person viewpoint evokes the strongest sensorimotor responsiveness in both alpha and beta ranges, compared to third-person or lateral viewpoints.

Recognizing this critical impact of perspective on motor network engagement, our experimental design utilizes strictly kinesthetic MI instructions and first-person MO videos to maximize sensorimotor resonance. By optimizing these parameters, we aim to generate robust, highly distinguishable ERD features to maximize single-trial BCI classification across all modalities.

### Embodied Cognition and the Neural Overlap of Action and Language

The embodied cognition framework challenges the traditional view of amodal semantic processing by postulating that conceptual representations of language are deeply grounded in our sensorimotor experiences [25, 26]. A cornerstone of this theory is the semantic somatotopy of action words: comprehending verbs that refer to body-part-specific movements (e.g., “kick” for legs, “pick” for arms) automatically recruits the same neural circuits in the primary motor and premotor cortices that are involved in the actual execution of those actions [28, 43] (but see [44, 45] for methodological challenges and replication failures in embodied cognition experiments). This overlap suggests that the human brain relies on an internal, covert simulation of the described action to fully process linguistic meaning.

#### Frequency Dynamics of Action-Language Overlap

In the frequency domain, electrophysiological studies have demonstrated that processing action-related language modulates sensorimotor rhythms in ways that directly mirror physical movement. Moreno et al. [46] found that the comprehension of action language, but not abstract language, causes significant ERD in the mu (8–13 Hz) and low beta (15–20 Hz) rhythms over central electrodes (C3, Cz, C4), in a manner highly similar to observing real actions. Building upon this concept of motor resonance, Klepp et al. [47] extended the investigation to verb-motor priming, demonstrating that when a verb’s implied effector (e.g., hand or foot) is congruent with a subsequent motor response, alpha and beta power suppression in body-part-specific regions is reduced. This suggests that the shared neuronal assemblies between language and action undergo repetition suppression when semantic and motor commands overlap. Providing a nuanced contrast, Schaller et al. [48] investigated whether this motor resonance is strictly limited to literal action contexts. They observed significant beta (16–25 Hz) desynchronization not only during the observation of prototypical arm movements and concrete action sentences, but also during the processing of action verbs embedded in abstract action sentences, such as “I have drawn the consequence”. This indicates a broader tendency for the motor system to participate in meaning constitution even when action language is used abstractly, illustrating a flexible, graded sensitivity of sensorimotor oscillations to embodied semantics.

Motivated by this graded sensitivity, the present study directly compares the mu and beta ERD/ERS dynamics of Action Words (AW) against both Motor Imagery (MI) and Motor Observation (MO) within a standardized BCI framework. By mapping these effector-specific (arms versus legs) oscillatory signatures across modalities, we aim to determine if the embodied resonance of language generates spectral features distinct and robust enough to drive single-trial BCI classification.

#### The Temporal Window of Semantic and Motor Integration

Beyond identifying where action language is processed, high-resolution temporal analyses have been crucial in determining when the semantic and motor networks converge. Boulenger et al. [49] provided early evidence that the cross-talk between language and motor planning is highly rapid and automatic. They showed that even the subliminal display of action words interferes with motor planning and modulates the Readiness Potential (RP) within the first 200 ms of processing. To systematically disentangle the time course of these conceptual and motoric stages, Cervetto et al. [50] examined Event-Related Potentials (ERPs) during an implicit lexical decision task. They discovered a unique neural blending: manual action verbs involved a significantly reduced N400 amplitude (indexing semantic integration) while simultaneously generating greater modulations of frontal motor-related cortical potentials (MRCPs), specifically the RP. Crucially, the authors highlighted that the effector-specific modulations of both the semantic (N400) and motoric (RP) markers overlapped in a precise temporal window of 380 to 440 ms after word presentation, revealing the exact time span where semantic understanding and action preparation reach their maximal convergence. Further supporting this temporal framework, Dalla Volta et al. [51] refined the signal study separating it in two stages: the early and late semantic process. Initial lexical-semantic access occurs within the first 250 ms of word presentation. Then, the sustained N400 divergence reflects the continuous integration and evaluation of semantic information, aligning perfectly with the sustained motor preparation tracked by the MRCPs.

Building upon these temporal benchmarks, our study systematically tracks the overlapping evolution of semantic integration (N400) and motor preparation (MRCP) potentials during action word processing. By contrasting this unique neurolinguistic timeline against the strictly visuomotor and kinesthetic stages of MO and MI, respectively, we aim to precisely delineate how early lexical decoding translates into somatotopic action simulation across the embodied cognition continuum.

### Direct-Speech and Action Word BCI Classification

While motor imagery (MI) has traditionally been the gold standard for Brain-Computer Interface (BCI) control, generating consistent and distinguishable MI signals can be cognitively exhausting and unintuitive, often leading to “BCI illiteracy”. Drawing on the evidence of embodied cognition, researchers have begun integrating linguistic and speech-related tasks to evoke stronger, more reliable sensorimotor features, thereby bridging the gap between semantic processing and BCI performance.

#### Action Words and MI for Enhanced Classification

To overcome the weak features evoked by traditional MI, Zhang et al. [52] proposed a novel hybrid BCI paradigm, combining covert verb reading with motor imagery. Participants were instructed to covertly read specific verbs while simultaneously imagining the corresponding hand or foot movements. This combined semantic-motor processing yielded much clearer, somatotopically distributed spatial patterns and significantly enhanced the mu ERD compared to the traditional MI paradigm, leading to substantially higher Support Vector Machine classification accuracies. Taking this multimodal approach a step further, Tong et al. [53] explored a paradigm integrating speech imagery (silent reading of Chinese Pinyin) with writing imagery. They found that the dual-task (reading and writing imagery) activates the Broca and Wernicke areas, which reside in close proximity to the motor cortex. These sensorimotor representations from semantic understanding induced a highly stable and long-lasting ERD. This method raised binary classification accuracy from 68.96% in traditional MI to 77.03%. Complementing the hybrid approaches, Tøttrup et al. [54] evaluated whether covert speech could be decoded on its own as an independent BCI control class alongside motor imagery. Their system successfully classified covert speech from single-trial EEG with a 67% accuracy. This result confirms that covert speech classes are highly feasible and can be effectively integrated into combined speech-motor BCI decoders for improved usability and a larger repertoire of commands. Selim et al. [55] successfully gamified the data acquisition process for Speech Imagery BCIs. By implementing a “Game with a Purpose”, participants navigated a virtual robot through a maze using five actions that represented specific imagined words. This interactive approach significantly improved participant engagement and enjoyment during the strenuous collection of imagined speech data, all while achieving a robust 69.10% classification accuracy using a Random Forest classifier.

Our study implements traditional machine learning pipelines, using the temporal and frequency domain features, to systematically evaluate and compare not only the offline single-trial decodability of Action Words (AW), Motor Imagery (MI), and Motor Observation (MO), but also their continuous temporal dynamics in a simulated online (over time) classification scenario. Crucially, to validate the pure generalization power of these paradigms, our online classification framework introduces completely unseen stimuli (“New AW”) to test the decoders against previously trained words (“Seen AW”). We aim to evaluate AW as a candidate control signal for real-world BCIs.

### Imagery Vividness and Mental Workload Assessment for BCI

Beyond decoding accuracy, the usability of a BCI paradigm depends on whether it is easy to learn, low in effort, and operable by most users; these factors are decisive for real deployment. MI, the dominant self-paced control strategy, is cognitively demanding because it draws on working memory, attention and imagery ability [56]. Madan and Singhal [57] identify these higher-level cognitive requirements as a central obstacle to reliable MI-based control. The MI-BCI demand is unevenly distributed across users. A substantial minority cannot achieve control with conventional MI (the “BCI-illiteracy” phenomenon) with roughly one in five users failing to reach reliable performance [18], and elevated theta and low alpha power indexing this difficulty even before training [19]. Likewise, subjective BCI workload has been measured using the NASA Task Load Index (NASA-TLX) [56, 58]. It assesses perceived workload across six dimensions (Mental Demand, Physical Demand, Temporal Demand, Performance, Effort, and Frustration), each rated on a 10-point bipolar scale. A pairwise comparison procedure determined the relative weighting of each dimension in computing a composite workload score, allowing paradigms to be compared on cognitive cost independently of decodability.

Performance also depends on user states and traits such as motivation and feedback [20, 21], and in particular on the vividness of a participant’s motor imagery: individuals who generate more vivid kinaesthetic images tend to produce stronger, more separable sensorimotor rhythms, which is why imagery vividness is routinely characterised with the Vividness of Movement Imagery Questionnaire-2 (VMIQ-2) [59]. The VMIQ-2 is a 36-item self-report and 5-point Likert scale (1 = no image at all, 5 = perfectly clear and vivid) to assess three types of motor imagery (12 items per subscale): internal visual imagery, external visual imagery, and kinesthetic imagery. Imagery vividness, captured with this approach, characterises the baseline imagery ability a participant brings to the task and may partially account for outcome variability.

Moreover, subjective usability—task demand, effectiveness, learnability and preference—complements the mental strategy imagery and cognitive workload by capturing which paradigm users actually find easiest and most fluid to operate. Linguistic control strategies have been proposed partly on these grounds: covert verb reading can augment MI signals [52] and multimodal speech imagery raises MI decoding accuracy [53], suggesting language-based cues as a route to more usable imagery-based control. Action-word reading extends this logic—if it engages sensorimotor representations at lower effort than explicit imagery, it may offer a more accessible control strategy.

Together, cognitive load and the high inter-individual variability motivate evaluating a candidate BCI paradigm not only by its classification rate but by the workload it imposes and the subjective usability it affords. We therefore assess AW, MI and MO not only through neural and decoding measures but through the NASA-TLX, the VMIQ-2 and a usability questionnaire, treating the study as a usability comparison and an initial validation of action words as a BCI control strategy.

To summarize, the present study aims to explore Action Words as an alternative paradigm for robust BCI control. Using a within-subjects experimental design, we systematically evaluate AW against classical MI and MO benchmarks. We analyze and compare the electrophysiological responses across both temporal and spectral domains, validating classification performance under both offline and real-time online configurations. As a novel approach, we also incorporate unseen stimuli classifications for AW and MO to assess generalization performance when novel stimuli appear during online decoding. Finally, we evaluate subjective user experience by collecting standardized metrics on cognitive workload and usability. Thus, our findings seek to clarify how embodied language networks can be practically integrated in BCI to build more intuitive and reliable interfaces.

## Materials and methods

### Overview

We conducted an offline/online BCI experiment, recording the EEG during a single recording session. The experiment examined the feasibility of using Action Words (AW) as a BCI paradigm and compared it with established Motor Imagery (MI) and Motor Observation (MO) paradigms. The arm task for MI consisted of imagining a right-hand movement; for AW, participants mentally read and rehearsed an arm-related action word; and for MO, they watched a corresponding first-person perspective video. The analogous leg tasks involved imagined leg movement, leg-related action word rehearsal, and leg-action video observation, respectively. Participants completed two offline and one online run of each experimental condition (AW, MI, MO) in a counterbalanced order. Each offline run consisted of 20 trials per task; each online run consisted of 10 trials per task (arm vs. leg). Trial duration was 9 seconds for offline and 10 seconds for online runs (which included neurofeedback). We collected the VMIQ-2 [59] and demographic information before the experiment, and the NASA-TLX [58] after the second run of each experimental condition. At the end of the session, participants completed a usability questionnaire for each condition. We evaluated the paradigms using Movement-Related Potentials (MRP) [60], Event-Related Spectral Perturbation (ERSP) [38, 61], spectral parameterisation (FOOOF) [62, 63], offline and online classification rates, NASA-TLX, and usability questionnaires. The experiment was approved by the Ethics Commission of the Institución Universitaria de Envigado (September 14, 2021 - COD_00-205). The data collection ran from 3rd April 2024 to 16th May 2024. The complete dataset and analysis scripts are available at this link.

### Participants

We collected EEG data from 29 healthy, right-handed participants (14 female) on a voluntary basis. All were Spanish speakers, predominantly engineering students (one lecturer, one lawyer, and one marketing/business professional) from the Institución Universitaria de Envigado, Colombia. Ages ranged from 18 to 30 years (*M* = 21.89, *SD* = 3.91). All participants reported normal or corrected-to-normal vision and denied any neurological or psychiatric disorder, or drug use. None had prior BCI experience; only one had previously used EEG for other purposes. Participants were informed orally and in writing about the procedure and EEG recording. All gave written informed consent.

Two participants were removed from the EEG analyses based on the data-quality check (post hoc, see Signal Processing subsection): Subject 25 was excluded for a persistent 30 Hz spectral artefact present uniformly across all conditions and channels (identified during spectral parameterisation; inconsistent with a neural source), and subject 10 for a globally corrupted recording in which the central electrodes remained at railing amplitude throughout (uncorrectable by artefact reconstruction). In addition, any subject *×* condition dataset retaining fewer than 10 usable epochs after artefact rejection was excluded from that condition’s analyses on a data-driven basis (this affected the MI recording of one further participant and the arm/leg split of another). The resulting EEG samples were *n* = 27 (AW), *n* = 26 (MI) and *n* = 26 (MO) for the condition-level analyses. Four participants (subjects 2, 23, 26 and 27) decided to stop the experiment after the offline stage due to time constraints, resulting in a final online classification sample of *n* = 22. From those four, only two did not complete the usability questionnaire, resulting in a final usability sample of *n* = 26. NASA-TLX and VMIQ-2 were fully completed by all participants.

### Materials

#### Action Words Selection

The Lancaster Sensorimotor Norms provide sensorimotor strength ratings for 39,707 concepts across six perceptual modalities (touch, hearing, smell, taste, vision, and interoception) and five action effectors (mouth/throat, hand/arm, foot/leg, head excluding mouth/throat, and torso), collected from 3,500 participants [64]. We initially selected 25 high-ranking words on the foot/leg and hand/arm action-effector dimensions, then chose the five most appropriate for the experimental setup accounting for the requirement that each word be reproducible as a first-person perspective video. The selected hand/arm action words (Spanish translations in parentheses) were: “Write” (*Escribir* ), “Throw” (*Lanzar* ), “Cut” (*Cortar* ), “Plug” (*Conectar* ), and “Clap” (*Aplaudir* ). The selected foot/leg action words were: “Walk” (*Caminar* ), “Sit” (*Sentar* ), “Step” (*Paso*), “Jump” (*Saltar* ), and “Kick” (*Patear* ). Two words were adapted from the original English to better represent the video activity: “Plug” became *Conectar* (connect) and “Step” became *Marchar* (march, i.e. alternately lifting and lowering the knees). Fig 1 shows the average Lancaster Norms ratings for the selected words across Action, Perceptual, and Sensorimotor dimensions. Action ratings exceeded 4.0 for the corresponding effector; visual ratings within the Perceptual and Sensorimotor dimensions were similarly elevated, confirming that the stimuli represent motor-grounded actions with high sensorimotor relevance for BCI. The linguistic properties of the chosen words are summarized in Table S1.

**Fig 1.**
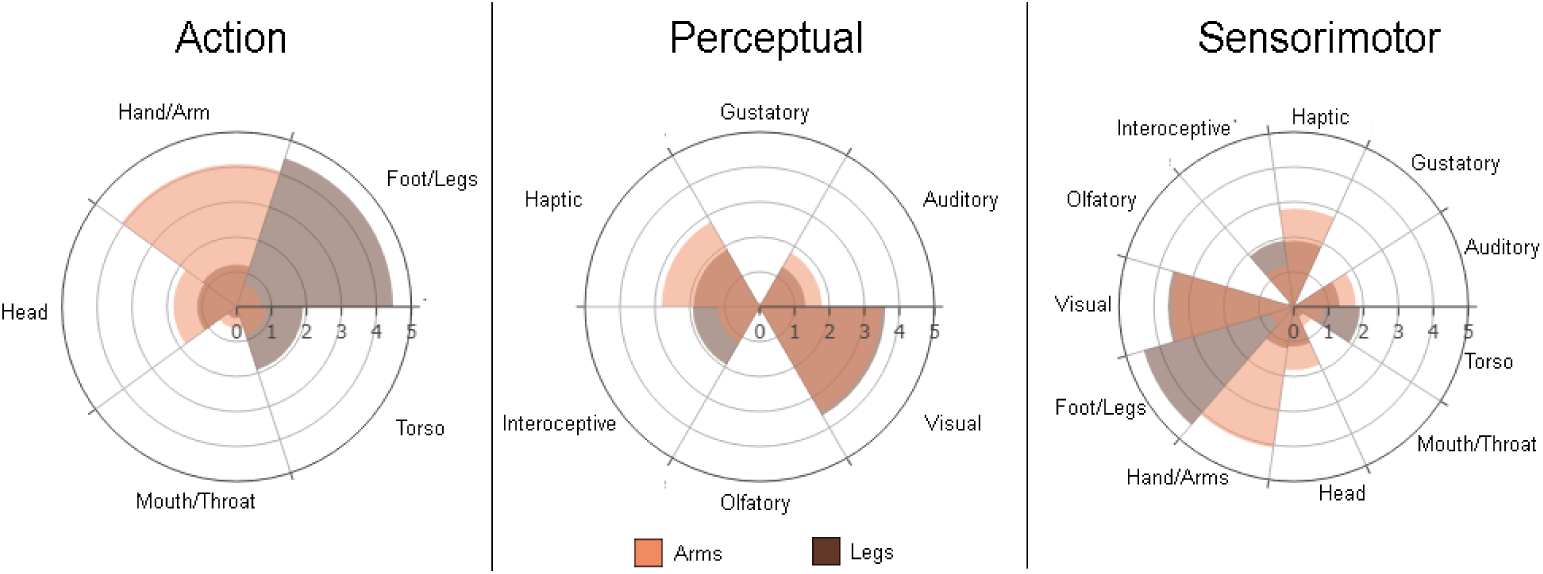
Sensorimotor Lancaster Norms ratings. Average ratings for the selected Arm and Leg Action Words across three dimensions: Action, Perceptual, and Sensorimotor. Arm and Leg words show a clear corresponding effector rating in the Action and Sensorimotor dimensions, while receiving comparable Visual ratings in both Perceptual and Sensorimotor dimensions.

#### Motor Observation videos

Following Angelini and colleagues’ findings that first-person perspective maximises sensorimotor responsiveness [23], we recorded 120 videos from a first-person viewpoint. To promote generalisation and minimise perceptual distraction, videos were recorded across different environments and with distinct individuals performing each action, using several camera systems while maintaining high image quality. Six unique videos were recorded per action word and per limb (hand/arm and foot/leg). Gender-matched video sets were created for female and male participants. The complete video library is available at this link.

### Procedure

After giving their informed consent, participants sat comfortably and were instructed to minimise movement during recordings. The experiment ran on an ASUS ROG Strix G15 laptop (AMD Ryzen 7 6800HS, 3.20 GHz, 16 GB RAM, 15.6” screen size, Windows 11 Pro 64 bits) placed 60–80 cm from the participant. Action words were displayed at the centre of the screen in white Arial font on a black background at a visual angle of approximately 3.0–6.0 degrees. Videos were presented at 800 *×* 800 pixels in the centre of the screen. Motor Imagery cues (directional arrows and fixation crosses) were rendered in white at the screen centre. Stimulus presentation was controlled using PsychoPy 2023.

The experiment comprised the typical BCI offline training/calibration and one pseudo-online neurofeedback stage. During online runs, a percentage was displayed to participants as neurofeedback. This value was not derived from the classifier. Its per-trial baseline followed a predetermined schedule that increased approximately linearly across the session (from 50% on the first trial to about 80%, reaching 100% on the final trial), identical for all participants. Within each trial, the current value was then multiplied by a random factor drawn uniformly from [1, 2), creating a random increase of between 0 and 100% of the current value, with the result constrained to the [50, 100]% display range. The result was a positively-biased percentage that was programmed to rise gradually over the session and was statistically independent of the participant’s EEG. This artificial feedback was intended to sustain motivation and engagement during the closed-loop task, in line with evidence that positive feedback supports self-regulation in motor-imagery BCI [20, 21]. All online classification results reported here were computed offline from the recorded EEG using the trained decoders and are therefore independent of the displayed feedback. Because the feedback was non-contingent (independent of the participant’s EEG), we do not interpret online performance as feedback-driven learning.

Each trial followed a fixed sequence (Fig 2): 3 s of rest (black screen) followed by a 440 Hz auditory tone presented together with a central fixation cross as a preparation/attention cue (1.5 s offline, 1.0 s online). Then, 3 s of motor task cue (action word, arrow with fixation cross, or video); 2 s of neurofeedback (online only); and an inter-trial interval (1.5 s offline, 1.0 s online). Total trial duration was 9 s for offline and 10 s for online. For the AW condition, participants were instructed to mentally read the presented word and vividly rehearse the associated motor action. In the MO condition, participants observed the first-person perspective video without performing any overt or imagined movement. In the MI condition, following Neuper et al. [42], participants were encouraged to adopt a *kinesthetic* imagery strategy (focusing on the felt sensation of the movement rather than its visual appearance), as this approach has been shown to elicit stronger sensorimotor rhythms and improve classifier performance [42].

**Fig 2.**
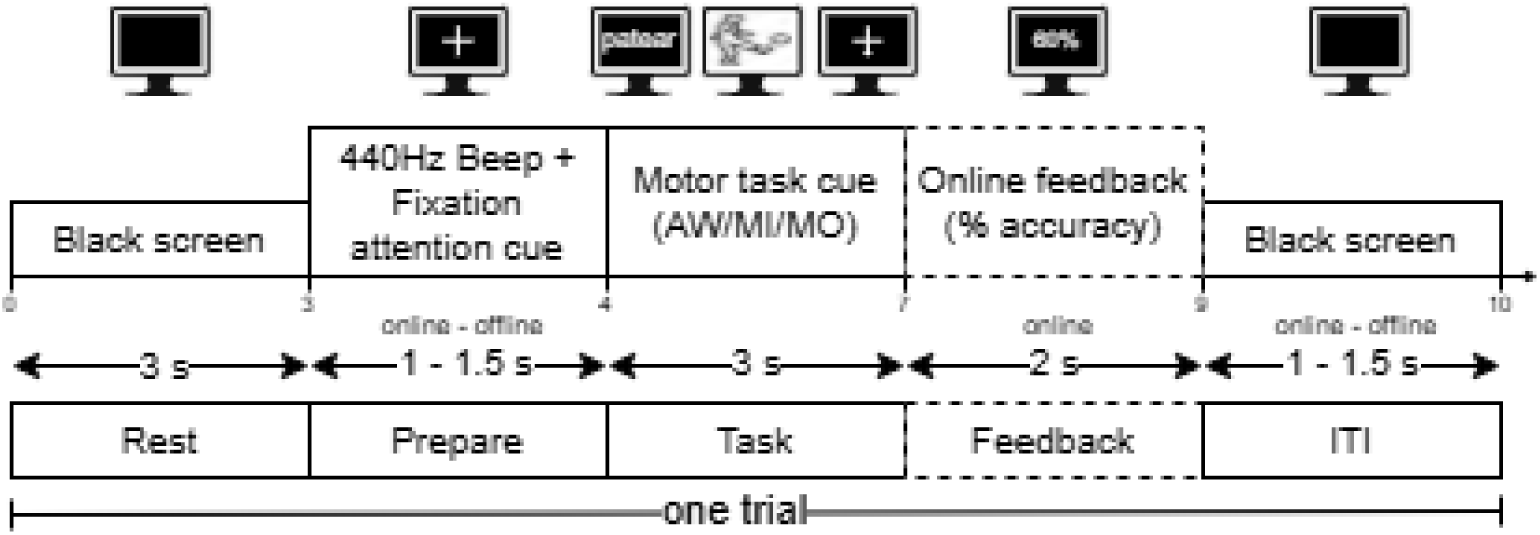
Experimental timing. Each trial begins with 3 s of rest (black screen), followed by a preparation/attention cue combining a 440 Hz tone with a central fixation cross (1.0 s online, 1.5 s offline trials). Then, 3 s of motor task cue, and in online runs only, a 2 s neurofeedback screen displaying a percentage followed. Each trial ended with a fixed inter-trial interval (1.0 s online, 1.5 s offline trials). All phase durations were fixed. Total duration is 9 s (offline) and 10 s (online). The percentage shown online was an artificial, positively-framed value independent of the participant’s EEG (see Methods).

Participants completed two offline and one online run per condition, with condition order balanced across participants using a three-sequence cyclic Latin square (AW *→* MI *→* MO, MI *→* MO *→* AW, MO *→* AW *→* MI), so that each condition occupied each ordinal position. Each offline run comprised 40 trials (20 arm, 20 leg), for a final set of 80 trials plus one online run containing 20 trials (10 per task). A 5-minute rest was provided between runs to mitigate cognitive fatigue. At the start of the session, participants completed the VMIQ-2 and provided demographic information. NASA-TLX workload ratings were collected after the second offline run of each condition. The session concluded with a subjective usability questionnaire. The experiment lasted around 90 minutes to be completed.

### Data Acquisition and Analysis

#### Apparatus

EEG was recorded with a Unicorn Hybrid Black amplifier (g.tec medical engineering GmbH, Schiedlberg, Austria; *±*150 mV input range, 24-bit resolution, 250 Hz sampling rate). Eight hybrid electrodes were placed according to the standard 10-20 system over frontal (Fz), central (C3, Cz, C4), parietal (PO7, Pz, PO8), and occipital (Oz) sites. Recordings were synchronised with PsychoPy via Lab Streaming Layer (LSL).

#### Signal processing

All EEG processing was performed in EEGLAB 2024.2.1 [61] under MATLAB 2023b. Continuous data were high-pass filtered at 0.5 Hz and low-pass filtered at 40 Hz using zero-phase FIR filters (pop_eegfiltnew). The 0.5 Hz high-pass preserves the slow movement-related potentials required for the MRP analysis while removing drift, and the 40 Hz low-pass attenuates EMG and, being below 60 Hz, also removes mains line noise, so no additional notch filter was applied. Because the montage comprises only eight channels, we deliberately avoided processing steps that reduce rank or spatial information. No automatic channel rejection or interpolation was performed. Artefacts were instead suppressed with Artefact Subspace Reconstruction (ASR; pop_clean_rawdata) configured for *burst correction only* (ChannelCriterion = off, FlatlineCriterion = off, BurstCriterion = 20, WindowCriterion = off, BurstRejection = off), so high-variance transients were reconstructed in place while the continuous timeline and the full channel set were preserved. A BurstCriterion of 20 was chosen because more aggressive thresholds (*≤* 15) misidentified genuine mu/beta oscillations during Motor Imagery as artefactual. Finally, the data were re-referenced to a common average reference (CAR) over all eight channels, applied as the single, consistent reference for every subsequent analysis (ERSP, FOOOF, MRP/ERP and classification). Independent Component Analysis was not performed, as an 8-channel montage does not support meaningful decomposition. We note that an average reference over only eight sparse electrodes is biased relative to an ideal (infinity) reference; this is stated as a limitation later in the discussion.

Cleaned continuous files were segmented into two epoch sets:

1. *ERSP epochs:* [*−*4.0, 3.0] s relative to the task onset. The epoch was widened to reach the resting phase so that spectral power could be referenced to a genuine rest baseline ([*−*3.5*, −*1.5] s) rather than to the pre-cue period, which contains the auditory beep and fixation cross (a warning stimulus) and is itself desynchronised. A DC baseline was removed with pop_rmbase([*−*3500*, −*1500] ms).
2. *MRP epochs:* [*−*0.5, 3.0] s relative to the task onset, with a conventional pre-cue baseline of [*−*200, 0] ms (pop_rmbase) applied after a 30 Hz low-pass filter to attenuate high-frequency muscle noise before ERP averaging.

Both arm and leg events were retained in a combined set (condition-level ERSP, FOOOF and MRP) and in task-specific sets (arm/leg ERSP and MRP). Epoch-level rejection was analysis-driven: it operated on the channels each analysis uses, so that any noisy parieto-occipital electrodes (Pz, PO7, PO8) could not discard otherwise valid motor epochs. The artefact rejection applied channel-specific voltage thresholds: *±*500 *µ*V for the frontal channel (Fz), which is most susceptible to ocular artefacts, and *±*150 *µ*V for motor channels (C3, Cz, C4). An additional statistical rejection step (pop_jointprob, local and global thresholds of 3 SD) removed epochs with improbable voltage distributions not captured by amplitude thresholding alone; it was applied to Fz, C3, Cz and C4 for the ERSP epochs and to Fz, C3, Cz, C4 and Oz for the MRP epochs. Note that although Fz was subject to a liberal amplitude threshold (*±*500 *µ*V) so that ordinary ocular artefacts would not discard otherwise usable epochs, it was still included in the joint-probability screening.

Of the 40 trials available per task, the mean number of retained epochs per participant (*M ± SD*) was, for the ERSP epochs: AW, 35.0 *±* 6.4 (arm) and 34.0 *±* 7.1 (leg); MI, 36.5 *±* 6.4 (arm) and 36.1 *±* 6.4 (leg); and MO, 35.8 *±* 4.3 (arm) and 36.2 *±* 3.4 (leg). For the MRP epochs the corresponding values were: AW, 33.3 *±* 5.2 (arm) and 33.4 *±* 5.5 (leg); MI, 35.0 *±* 5.5 (arm) and 34.9 *±* 6.0 (leg); and MO, 33.3 *±* 7.7 (arm) and 34.0 *±* 6.3 (leg). Across conditions this corresponds to a mean retention of roughly 83–91% of trials.

#### Event-related spectral perturbation (ERSP) and Movement-related Potential (MRP)

Event-Related Spectral Perturbation was computed with the newtimef function in EEGLAB using Morlet wavelets (frequency range 3–30 Hz; cycles [4, 0.5]; epoch limits [*−*4000, 3000] ms; rest baseline [*−*3500*, −*1500] ms; bootstrap significance *α* = 0.05 for electrodes C3, Cz and C4). Grand-average ERSPs were computed as the across-subject mean of the single-subject decibel maps, separately for each condition (AW, MI, MO) and task (arm, leg). In the patterns, three trial phases are visible: a task-free rest baseline ([*−*3.0, 1.5] s), an anticipatory (warning) phase (beep and fixation cross, [*−*1.5, 0] s) during which the sensorimotor rhythms already begin to desynchronise, and the post-cue and task execution phase ([0.0, 2.0] s).

Movement-Related Potentials were computed in the time domain from the MRP epochs at Fz, C3, Cz, C4 and Oz. For each participant and condition the epochs were averaged; the grand average was then computed across participants. Mean amplitude was extracted from four non-overlapping, peak-aligned windows defined from the observed morphology of the cue-evoked components: an early sensory window P1/N1 [0.10, 0.18] s, an early fronto-central positivity P2 [0.18, 0.28] s, a late positivity P3 [0.28, 0.50] s, and a late positive potential/slow wave LPP [0.50, 1.00] s (a pre-cue window [*−*0.20, 0] s served only as the baseline). Pairwise condition differences (AW vs. MI, AW vs. MO, MI vs. MO) and the arm-vs-leg contrast within each condition were assessed with non-parametric cluster-based permutation tests over the post-cue window (1000 permutations, two-tailed, *α* = 0.05; permutation_cluster_1samp_test, MNE-Python [65]), using subject-matched pairs.

#### Spectral Parameterisation (FOOOF)

To verify that condition differences in oscillatory power reflected genuine changes in periodic neural activity rather than broadband shifts in the aperiodic (1*/f* ) component, we parameterised the power spectra using the FOOOF (“Fitting Oscillations and One-Over-F”) algorithm [62] as implemented in the specparam Python toolbox. Power spectral densities (PSDs) were estimated using Welch’s method (window length: 1 s; 50% overlap; 1 Hz frequency resolution) over the task period [0.5, 3.0] s relative to cue onset separately for the arm and leg tasks (and pooled across tasks for the condition-level analysis). Following Gerster et al. [63], spectra were parameterised with the FOOOF fitted per participant at each channel (C3, Cz, C4) over [8, 24] Hz to exclude a low-frequency (theta) aperiodic bend (aperiodic mode fixed; peak width limits [2, 12] Hz; maximum three peaks; minimum peak height 0.05; relative peak threshold 1.5 SD). Fits with *R*^2^ *<* 0.85 or mean absolute error *>* 0.15 were excluded from the periodic statistics (13 of the fits per task, predominantly at C4), and one participant was removed as a spectral outlier (mean log-power *>* 3 SD from the group; subject 29 at C4). To confirm that aperiodic differences did not reflect low-frequency (delta) confounds, a delta-power control was run per channel [63]. The aperiodic exponent and offset and the mu (8–13 Hz) and beta (14–26 Hz) peak parameters were compared across conditions with Friedman tests followed by Wilcoxon signed-rank post-hoc tests and Bonferroni correction (*α* = 0.05); the final per-channel samples ranged from *n* = 26–27 (AW), *n* = 24–25 (MI), and *n* = 25–26 (MO).

#### Feature Extraction and Classification

Decoding was performed on the same cleaned, CAR-referenced, artefact-rejected epochs used by the EEG analyses, ensuring identical reference, rejection and participant sample across analyses. From each trial’s ERSP epoch we cropped a 2 s *task* window [0.5, 2.5] s and a 2 s *rest* window [*−*3.5*, −*1.5] s (the genuine resting phase). We compared four feature representations. Because the 8-channel montage has very low spatial resolution, we did not use Filter Bank Common Spatial Patterns [66]; instead we extracted, from all eight channels: (i) *band power* —log Welch power (256-sample window, 50% overlap) in the mu (8–13 Hz) and beta (13–30 Hz) bands; (ii) *ERP* —mean amplitude in four non-overlapping 500 ms windows of the 30 Hz-low-passed, per-epoch mean-subtracted signal; (iii) *combined* —concatenation of (i) and (ii); and (iv) *Riemannian*—the spatial covariance matrix of the raw window projected to the Riemannian tangent space [67], which captures spatial-oscillatory structure without the rank/channel limitations of CSP. All feature families are invariant to the epoch’s DC baseline, so training on rest-baselined epochs is compatible with the raw online windows.

Features (except the covariance pipeline, which operates on raw windows) were *z*-scored using statistics fitted within the training fold, and classified with shrinkage-regularised Linear Discriminant Analysis (solver = lsqr, shrinkage = auto; scikit-learn [68]); the Riemannian pipeline used a regularised (OAS) covariance estimate, tangent-space projection and the same LDA, all fitted inside each fold. Performance was estimated with stratified 5-fold cross-validation, with every transform fitted within folds to prevent leakage. Two binary contrasts were evaluated: rest vs. task (arm and leg pooled) and arm vs. leg. Subject *×* condition contrasts with fewer than 10 trials per class were excluded. The decoding performance was benchmarked against the statistically *adjusted* chance level for each subject’s trial count (upper one-sided binomial threshold, *α* = 0.05 [69]), which is *≈* 0.60 for the rest-vs-task trial counts and *≈* 0.66 for arm-vs-leg. For each condition and feature set we report the group mean accuracy, the number of participants whose accuracy exceeds their individual adjusted-chance level, and a group-level sign-flip permutation test of accuracy against the adjusted chance (5000 permutations).

Offline-trained models were applied to the online run using a 2 s sliding window advanced in 0.25 s steps across [*−*3.0, 7.0] s relative to the cue. For rest-vs-task the proportion of windows classified as “task” provided a continuous readout of task engagement; for arm-vs-leg the accuracy was tracked over time. Significance of the over-time curves was assessed with a subject-level sign-flip permutation test (1000 permutations): for rest-vs-task the null was “no change from each participant’s pre-cue level”, and for arm-vs-leg the null was chance (0.5); a curve leaving the resulting 95% null envelope was considered significant. For both the AW and MO conditions, one word/video per limb was withheld from offline training and reserved exclusively for the online session as a *novel* (unseen) stimulus: *Clap* (*Aplaudir* ) for the hand/arm set and *Kick* (*Patear* ) for the foot/leg set. The classifier was therefore tested on four words per limb (seen) and on a genuinely unseen word, constituting a true generalisation test. For MI, the same visual cue (directional arrow) was used and, consequently, all MI trials classified as “seen” stimuli, providing a memorisation-based reference condition.

#### Vividness of Movement Imagery Questionnaire-2 (VMIQ-2), NASA Task Load Index and Usability Questionnaire

The VMIQ-2 was administered before the experiment to characterise participants’ baseline motor imagery ability, which may influence BCI performance. NASA-TLX was collected after the second offline run of each condition to compare cognitive demands across the three paradigms. At the end of the experiment, a usability questionnaire was administered in which participants chose, for each of ten statements concerning task demand, effectiveness, learnability and preference, the condition (AW, MI or MO) that best fitted it. These forced-choice responses were summarised as counts per condition and compared against a uniform no-preference distribution with a chi-square goodness-of-fit test (df = 2), Benjamini–Hochberg False Discovery Rate (FDR)-corrected across the ten items. Finally, to test whether the subjective measures explained the neural and decoding results, VMIQ-2 subscale scores and the NASA-TLX factors were correlated with the per-subject EEG measures and the best offline arm-vs-leg accuracy using Spearman’s *ρ*. Analyses were run separately per condition (AW, MI, MO): VMIQ-2, being a trait, was correlated with each condition’s outcome, whereas NASA-TLX and the neural measures, being state variables, were correlated within the same condition. Correlations were computed per channel (mu and beta ERD, FOOOF mu-peak power and aperiodic exponent at C3/Cz/C4; ERP component amplitudes at Fz/C3/Cz/C4/Oz), and the *p*-values were corrected with the Benjamini–Hochberg false-discovery rate within each condition family; FDR-significant associations are treated as confirmatory and raw *p <* 0.05 associations as exploratory. Per-subject ERD was quantified as the decibel band-power change between the task [0.5, 2.5] s and rest [*−*3.5*, −*1.5] s windows (Welch), matching the ERSP baseline and metric.

## Results

### Frequency domain

The grand-average ERSPs (Fig 3), expressed as mean decibel change relative to the resting baseline [*−*3500*, −*1500] ms, revealed a typical event-related desynchronisation (ERD) across paradigms that differed in magnitude, bandwidth and topography. These maps describe within-condition deviations (legs and arms signals pooled) from the resting baseline (bootstrap significance *α* = 0.05). Motor Observation (MO) produced the strongest and most sustained modulation: a broadband ERD spanning the mu (8–13 Hz) and beta (15–30 Hz) ranges, maximal at Cz and C4 and present, though weaker, at C3. Motor Imagery (MI) produced a focal, sustained mu-band ERD (*≈* 8–13 Hz), strongest at Cz and C4 and weaker at C3, with limited spread into the low-beta range. Action Words (AW) elicited the weakest and most spatially diffuse response, a shallow mu/beta ERD intermediate between MO and MI. In all conditions a transient low-frequency power increase preceded the task onset (*≈ −*1500 to 0 ms), reflecting the evoked response to the warning beep and fixation cross rather than task-related dynamics.

**Fig 3.**
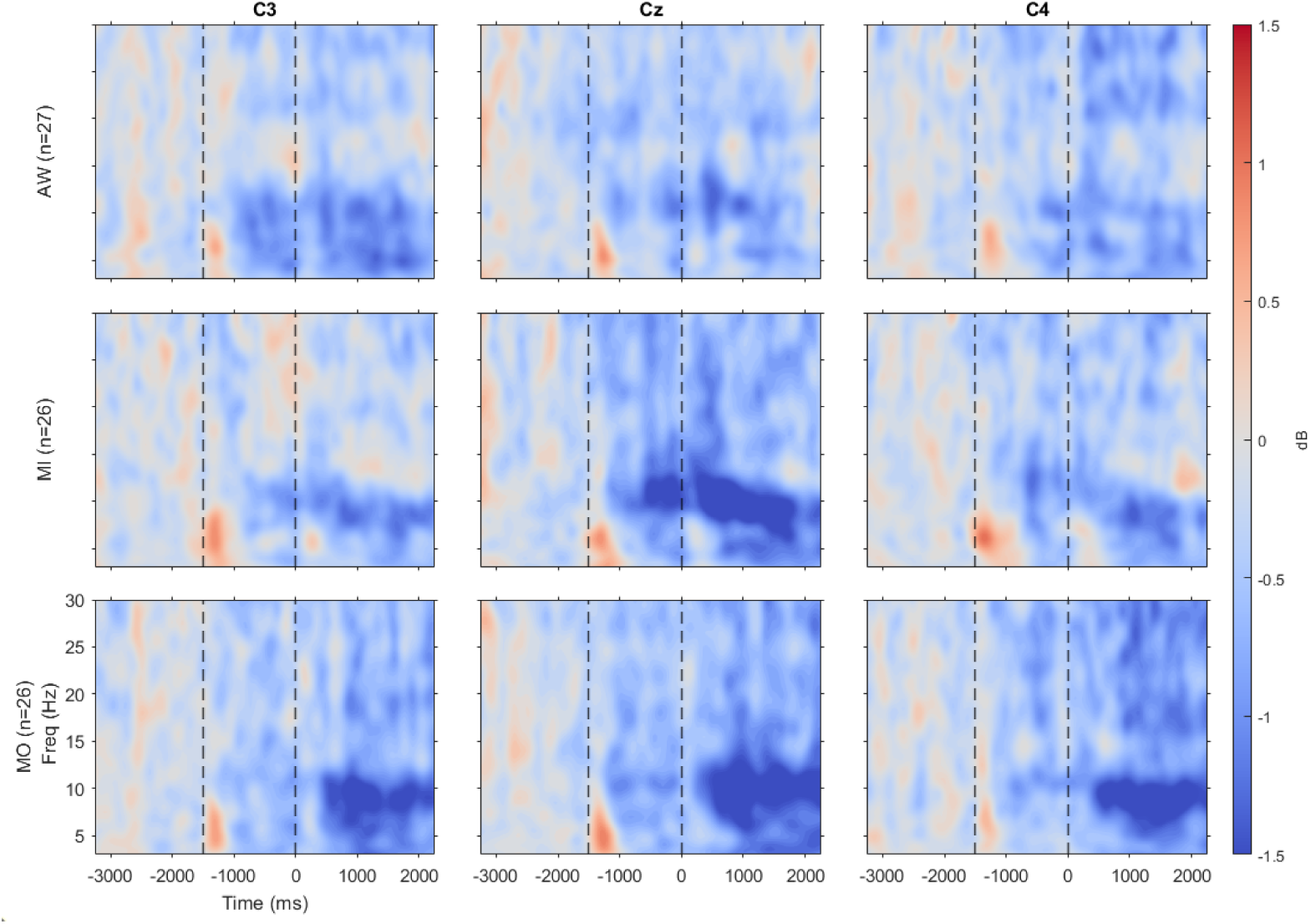
Grand-average event-related spectral perturbation (ERSP). Time-frequency power change (dB) relative to the resting baseline [*−*3500*, −*1500] ms, computed with newtimef (Morlet wavelets, 3–30 Hz) and averaged across participants, for Action Words (AW), Motor Imagery (MI) and Motor Observation (MO) (rows) at C3, Cz and C4 (columns); arm and leg trials pooled. Blue colours indicate desynchronisation (ERD; power decrease) and red colours synchronisation (ERS; power increase). The right dashed vertical line marks cue onset (0 ms); the left dashed line marks the end of the resting baseline (*−*1500 ms). *n* per condition is given in each row label. We found a partially supported sensorimotor mu/beta desynchronization gradient, where MO elicited the strongest and spatially spread pattern, followed by MI (non-significant) and AW (significant) the weaker.

The grand-average ERSP showed the canonical mu/beta ERD graded by intensity, with MO *>* MI *>* AW. This ordering was reflected in post-cue ERD magnitude but reached significance only for beta at C4, where MO desynchronised more strongly than AW (Friedman *χ*^2^(2) = 6.00, *N* = 25, *p* = .050, *W* = 0.12; Wilcoxon MO *>* AW, *Z* = 2.89, *p*_corr_ = .008, *r* = 0.58; MI vs. MO *p*_corr_ = .10). Mu-band differences followed the same MO *>* MI *>* AW direction but did not reach significance.

Splitting trials by effector (Supporting Information, S1 Fig for Arms and S2 Fig for Legs), the task-related patterns presented for Arms and Legs reproduce the same condition ordering (MO *>* MI *>* AW) and mu/beta ERD topography at C3/Cz/C4 for both effectors (stronger Cz for Legs). A subject-matched arm-leg cluster permutation test revealed no systematic effector dissociation.

### Spectral parameterisation — aperiodic and periodic components

Power spectra were parameterised with FOOOF/specparam over 8–24 Hz to separate periodic peaks from the aperiodic 1*/f* background [62, 63]; fits were good (mean *R*^2^ = 0.91–0.97), and channel fits with *R*^2^ *<* 0.85 (predominantly at C4) were excluded from the periodic analysis. We performed the condition-wise (pooled arms + legs, not shown) and effector-wise (legs and arms, Fig 4) analysis. Initially, the aperiodic parameters did not distinguish the paradigms at any sensorimotor channel when we pooled the signals: neither the exponent nor the offset reached significance (*N* = 25; all *W ≤* 0.10, smallest *p* = .087 at Cz). In the periodic domain, the only pooled effect was in the mu band: mu peak power was greater for MI than AW at C3 (Friedman *χ_F_*^2^ (2) = 6.22, *N* = 9, *p* = .045; AW *<* MI; post-hoc from Wilcoxon *Z* = *−*2.547, *r* = 0.849, *p*_corr_ = .0234). Beta power showed no significant differences when pooled across effectors.

**Fig 4.**
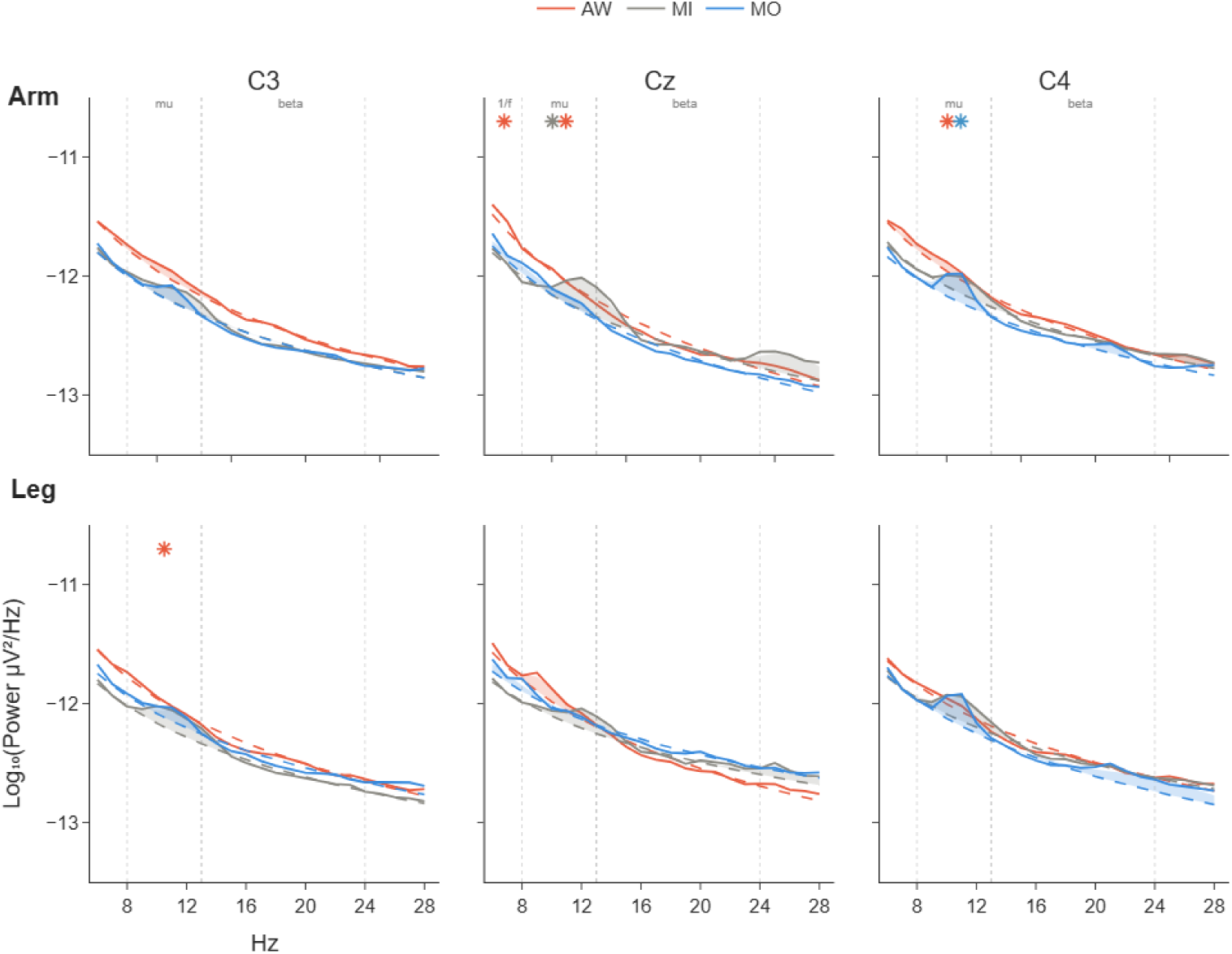
Grand-average PSD with FOOOF decomposition, by effector. Power Spectral Density for AW, MI and MO at C3, Cz, C4, split into arm (top) and leg (bottom) tasks. Solid = original log-power; dashed = aperiodic fit; shaded = periodic peaks. Coloured asterisks mark Bonferroni-corrected pairwise differences (*p*_corr_ *<* 0.05): orange = AW vs. MI, blue = AW vs. MO, grey = MI vs. MO, placed over the mu, beta or 1*/f* region concerned. Vertical dashed lines delimit mu (8–13 Hz) and beta (14–24 Hz). Spectral parameterization confirmed that oscillatory differences come from genuine mu-band modulations (specifically higher peak power during Motor Imagery). However, beta power showed no significant differences and mu peaks were only present in a small subset of participants.

At the effector level (Fig 4), the only aperiodic difference was a higher offset for AW relative to MI at the midline (Cz) in the arm task (Friedman *χ_F_*^2^ (2) = 10.16, *N* = 25, *p* = .006; AW *>* MI; post-hoc from Wilcoxon *Z* = *−*3.296, *r* = 0.659, *p*_corr_ = .0015; 1*/f* asterisk in the figure); because Cz also showed a low-frequency (delta) power difference in that task, this effect is interpreted with caution and not as a robust aperiodic dissociation.

On the other hand, the periodic component presented differences in the mu band over the motor cortex (Cz and C4 for arms, C3 for legs) and were driven by MI. MI exceeded AW (orange asterisks, Fig 4) in the mu peak power at C3 in the leg task (Friedman *χ_F_*^2^ (2) = 7.143, *N* = 7, *p* = .0281; AW *<* MI; post-hoc from Wilcoxon *Z* = *−*2.366, *r* = 0.894, *p*_corr_ = .0469) and in the mu centre frequency at Cz (Friedman *χ_F_*^2^ (2) = 8.0, *N* = 7, *p* = .0183; AW *<* MI; post-hoc from Wilcoxon *Z* = *−*2.366, *r* = 0.894, *p*_corr_ = .0469) and C4 (Friedman *χ_F_*^2^ (2) = 7.0, *N* = 8, *p* = .032; AW *<* MI; post-hoc from Wilcoxon *Z* = *−*2.38, *r* = 0.842, *p*_corr_ = .0469) in the arm task. Meanwhile, MO presented higher mu centre frequency than AW (blue asterisk, Fig 4) at C4 (Friedman *χ_F_*^2^ (2) = 7.0, *N* = 8, *p* = .0302; AW *<* MO; post-hoc from Wilcoxon *Z* = *−*2.380, *r* = 0.842, *p*_corr_ = .0156) but lower mu peak power than MI (grey asterisk, Fig 4) at Cz (Friedman *χ_F_*^2^ (2) = 6.0, *N* = 7, *p* = .0498; MO *<* MI; post-hoc from Wilcoxon *Z* = *−*2.366, *r* = 0.894, *p*_corr_ = .0469), both effects found in the arm task. Beta peak power and beta centre frequency showed no condition differences. Because a resolvable mu peak was present in only a subset of participants (*n* = 7–11 per channel), and C4 fits were frequently poor (especially for MO), the periodic effects are reported as exploratory and the C4 results down-weighted.

### Temporal domain

To characterise the time-domain evoked response, grand-average ERPs (mean *±* SEM) were computed at Fz, C3, Cz, C4 and Oz for each paradigm, with arm and leg trials pooled. Pairwise condition differences were assessed with non-parametric cluster-based permutation tests on the paired subject differences over the post-cue window (0–3 s). In Fig 5 these contrasts are coded by horizontal bars at the foot of each panel: grey for Motor Imagery (MI) versus Motor Observation (MO) and blue for MO versus Action Words (AW); the AW versus MI contrast (orange) yielded no significant cluster at any electrode and is therefore not marked. The evoked response was dominated by a large, early deflection in the MO condition that separated it from the two mental-rehearsal paradigms. MO produced a pronounced fronto-central (Fz) negativity, peaking around 300–500 ms and reaching approximately *−*4 *µ*V, together with a strong, polarity-inverted positivity of comparable magnitude at the occipital site Oz (approximately +3 *µ*V). This represents the expected visual-evoked signature of watching the action videos. The cluster tests confirmed this pattern.

**Fig 5.**
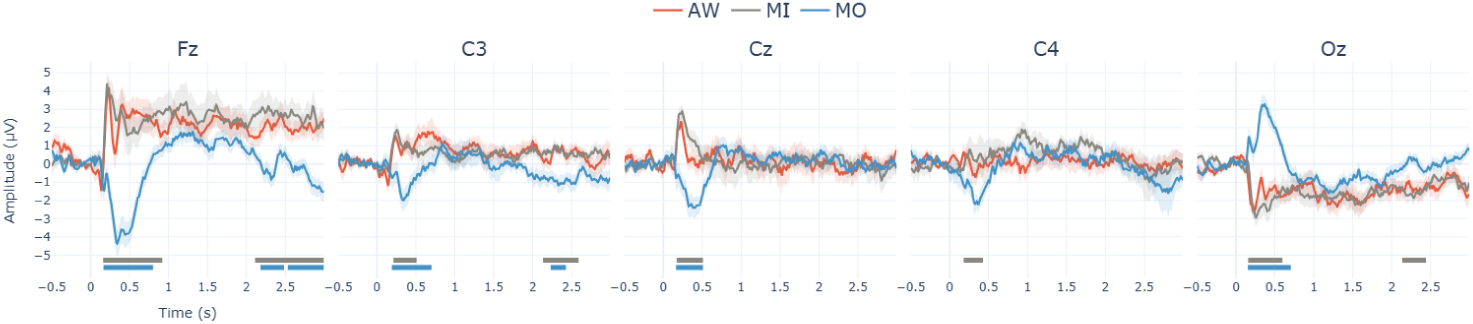
Grand-average movement-related potentials (MRP/ERP) by condition. Grand-average ERP (mean *±* SEM) at Fz, C3, Cz, C4 and Oz for Action Words (AW; orange), Motor Imagery (MI; grey) and Motor Observation (MO; blue), arm and leg trials pooled. Time zero denotes cue onset; epochs were baseline-corrected to [*−*200, 0] ms. Thick horizontal bars at the foot of each panel mark windows of significant pairwise difference (cluster-based permutation test, *p <* 0.05): grey (MI vs. MO) and blue (MO vs. AW). The AW vs. MI contrast produced no significant cluster and is not shown. AW and MI evoke statistically indistinguishable motor-preparatory potentials, whereas Motor Observation diverges.

An early cluster (150–920 ms) distinguished MO from MI at all five electrodes (Fz 160–920 ms, Σ*t*(25) = 915.32, peak_*t* = 9.77, *p* = .0020; C3 212–508 ms, Σ*t*(25) = 208.48, peak_*t* = 3.41, *p* = .0330; Cz 172–508 ms, Σ*t*(25) = 375.09, peak_*t* = 5.93, *p* = .0040; C4 180–428 ms, Σ*t*(25) = 169.34, peak_*t* = 3.23, *p* = .0450; Oz 156–596 ms, Σ*t*(25) = *−*610.74, peak_*t* = *−*8.68, *p* = .0030) and from AW at all electrodes except C4 (Fz 164–800 ms, Σ*t*(26) = *−*908.74, peak_*t* = *−*9.37, *p* = .0030; C3 192–700 ms, Σ*t*(26) = *−*446.95, peak_*t* = *−*5.62, *p* = .0020; Cz 164–508 ms, Σ*t*(26) = *−*319.61, peak_*t* = *−*5.52, *p* = .0070; Oz 152–704 ms, Σ*t*(26) = 768.45, peak_*t* = 8.61, *p* = .0030). The polarity of this early effect is reversed between the fronto-central and occipital sites: MO was more negative than MI and AW frontally (e.g. Fz Δ_MI-MO_ = +4.27 *µ*V, Δ_AW-MO_ = +4.76 *µ*V) but more positive at Oz (Δ_MO-MI_ = +3.89 *µ*V, Δ_MO-AW_ = +3.20 *µ*V), consistent with a visual-evoked response to the videos.

Beyond this early window, the MO divergence persisted into a late and sustained cluster (2100–3000 ms) at the frontal and occipital sites: at Fz, MI–MO between 2112–2996 ms (Σ*t*(25) = 735.98, peak_*t* = 4.83, *p* = .0020) and MO–AW across 2180–2484 ms (Σ*t*(26) = *−*224.05, peak_*t* = *−*3.64, *p* = .0410) and 2532–2996 ms (Σ*t*(26) = *−*450.85, peak_*t* = *−*5.40, *p* = .0150); at C3, MI–MO 2132–2588 ms (Σ*t*(25) = +308.80, peak_*t* = 3.66, *p* = .0150) and MO–AW 2232–2428 ms (Σ*t*(26) = *−*169.69, peak_*t* = *−*4.48, *p* = .0350); and at Oz, MI–MO 2136–2440 ms (Σ*t*(25) = *−*295.09, peak_*t* = *−*5.94, *p* = .0190). No late cluster emerged at Cz or C4, where the effect was confined to the early window. In contrast, both AW and MI elicited an early fronto-central positive peak (around 200–300 ms, approximately 2.7 *µ*V at Fz and Cz) followed by a lower-amplitude sustained positivity, with a corresponding mild negativity at Oz. The AW and MI waveforms were closely superimposed throughout the epoch. Critically, no significant difference emerged between AW and MI at any electrode or latency, indicating that the two mental-rehearsal paradigms produced statistically indistinguishable evoked responses, both of which differed from the visually driven MO response.

To test whether the evoked response discriminated the effector (arm vs. leg), grand-average ERPs were computed separately for the arm and leg trials of each paradigm, and the paired arm-leg difference was assessed at Fz, C3, Cz, C4 and Oz with cluster-based permutation tests over the post-cue window (0–1 s; Fig 6). Within the mental-rehearsal paradigms this contrast was null: neither Action Words (AW) nor Motor Imagery (MI) showed a significant arm-versus-leg cluster at any of the five electrodes, indicating that the ERP did not distinguish the read or imagined effector. Significant effector modulation was confined to Motor Observation (MO), where the arm and leg videos differed in visual content: MO produced a larger fronto-central negativity for arm than leg trials at Fz (240–380 ms, Δ = *−*2.10 *µ*V, Σ*t*(25) = *−*122.88, peak_*t* = *−*4.86, *p* = .0090; 624–832 ms, Δ = *−*1.86 *µ*V, Σ*t*(25) = *−*141.36, peak_*t* = *−*3.30, *p* = .0070) and C3 (200–448 ms, Δ = *−*1.56 *µ*V, Σ*t*(25) = *−*201.71, peak_*t* = *−*4.07, *p* = .0020), with Cz, C4 and Oz non-significant. Thus, the only robust arm-versus-leg modulation of the evoked response arose in MO, consistent with a stimulus-driven visual response rather than a somatotopic motor code. An exploratory analysis including the parietal electrode Pz (retained in the recording but excluded from the a-priori five-electrode montage and from epoch-level quality control because of being a noisy channel) revealed a single late arm-versus-leg cluster for AW (Pz, 424–600 ms, arm more negative than leg, Δ = *−*1.64 *µ*V, Σ*t*(26) = *−*155.93, peak_*t* = *−*4.27, *p* = .0060).

**Fig 6.**
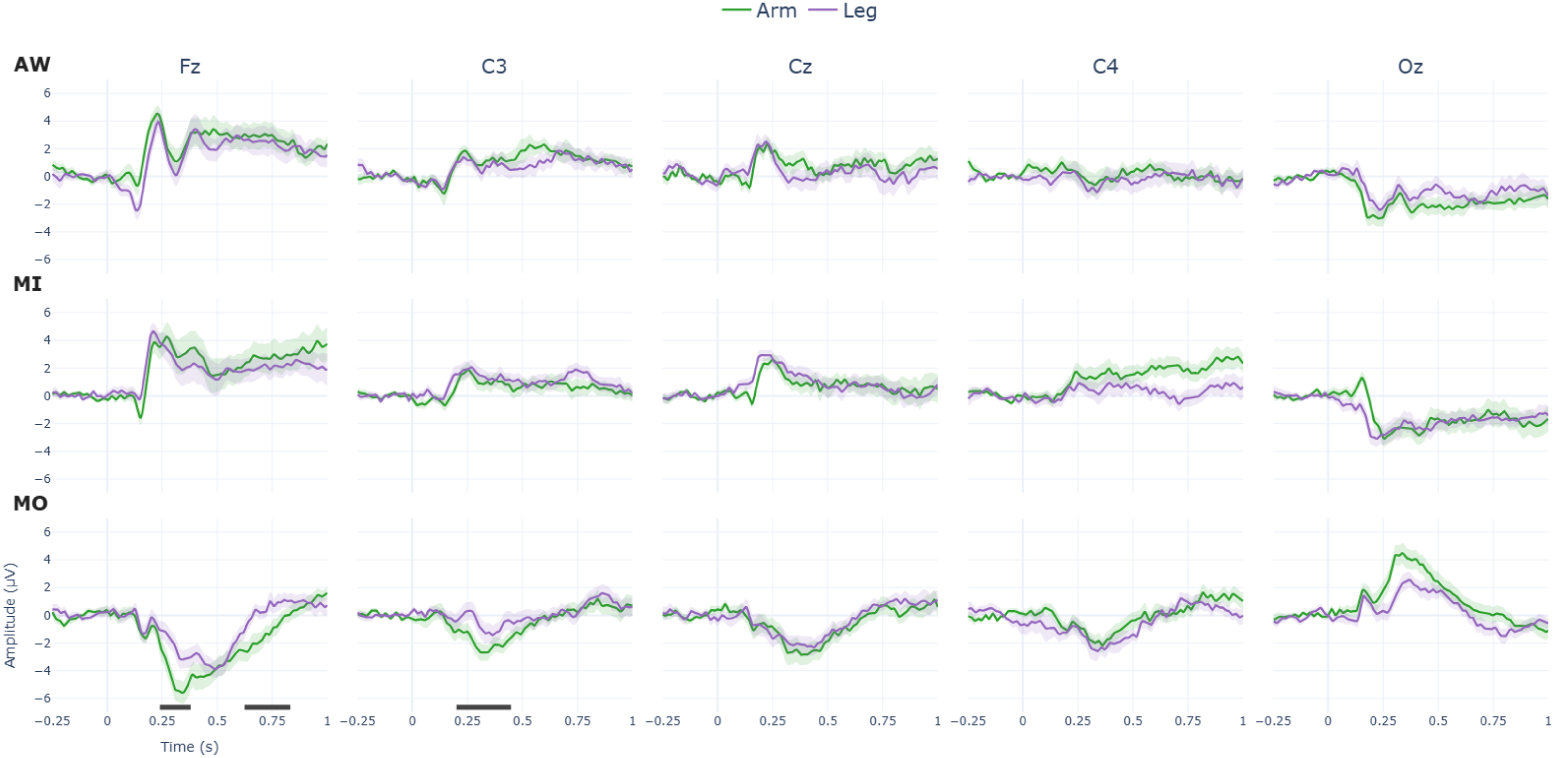
Arm versus leg movement-related potentials (MRP/ERP) per condition. Grand-average ERP (mean *±* SEM) for arm (green) and leg (purple) trials at Fz, C3, Cz, C4 and Oz, with conditions in rows (AW, MI, MO). Time zero denotes cue onset; epochs were baseline-corrected to [*−*200, 0] ms. Thick grey bars at the foot of each panel mark windows of a significant arm-versus-leg difference (cluster-based permutation test, *p <* 0.05, analysed over 0–1 s). Significant clusters occurred only in the MO condition (Fz, C3). No paradigm showed a reliable arm-versus-leg difference at any electrode or latency except for MO in Fz and C3 in specific clusters. The evoked response does not encode the effector, mirroring the arm-vs-leg decoding null reported later.

### Offline training

Fig 7 shows the offline decoding for two contrasts—rest vs. task (arm and leg pooled) and arm vs. leg—across four feature sets (band power, ERP, combined, and Riemannian tangent-space). Chance levels are shown as the grey (nominal = 0.5) and red (adjusted, *≈* 0.6) dashed lines. For rest-vs-task, accuracy was above the nominal level in every condition and ordered (MO *>* MI *>* AW), with the spectral (band-power) and combined feature sets clearly outperforming ERP alone (band power and combined *≈* 0.57–0.66; ERP *≈* 0.52–0.57; Riemannian *≈* 0.57–0.62). Benchmarked against the stricter adjusted chance level (*∼* 0.608), Motor Observation was the only paradigm to significantly exceed it when using the combined feature set (combined 0.660 *±* 0.021 [SEM], *t*(25) = 7.73, Wilcoxon *p* = .046 vs. adjusted chance, 57.7% responders). Band power alone in MO approached this threshold but did not reach statistical significance against adjusted chance (0.646 *±* 0.021, *t*(25) = 6.93, *p < .*001 vs. nominal chance, Wilcoxon *p* = .199, 61.5% responders). Motor Imagery reached but did not significantly surpass the adjusted level despite the largest responder rate and performing above nominal chance (combined: 0.635 *±* 0.019, *t*(25) = 6.98, *p < .*001 vs. nominal chance, Wilcoxon *p* = .303, 57.7% responders; band power: 0.627 *±* 0.022, *t*(25) = 5.68, *p < .*001 vs. nominal chance, Wilcoxon *p* = .468, 50.0% responders). Action Words, although significantly above the nominal 0.5 (combined: 0.567 *±* 0.016, *t*(26) = 4.25, *p < .*001; band power: 0.574 *±* 0.015, *t*(26) = 5.09, *p < .*001), did not approach the adjusted level (22.2–29.6% responders). The near equivalence of the combined and band-power sets, together with the weak ERP-only performance, indicates that the rest-vs-task signal is carried primarily by spectral power rather than by phase-locked potentials.

**Fig 7.**
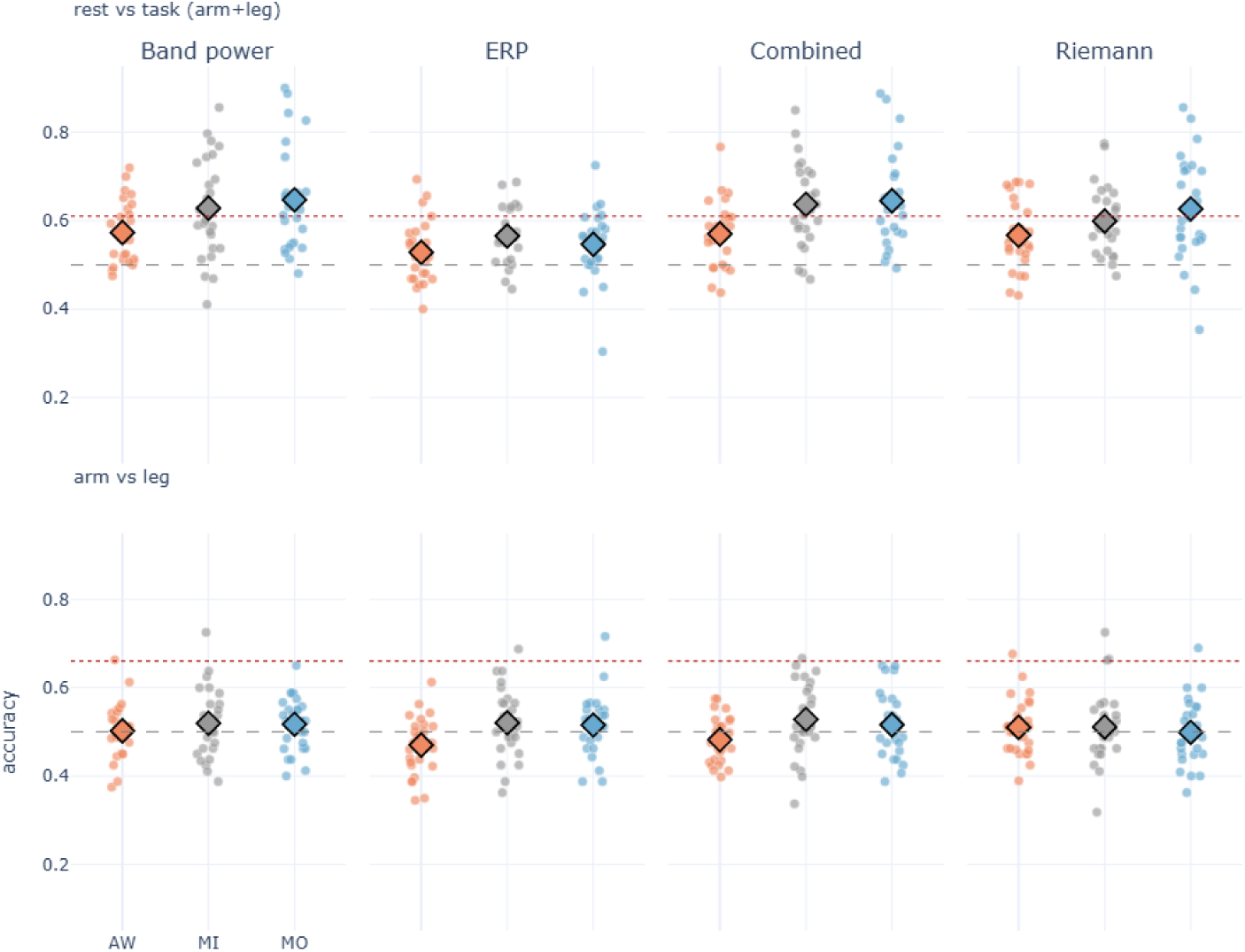
Offline classification accuracy by condition, feature set and contrast. Per-subject accuracies (dots) and group means (diamonds), 5-fold cross-validation, for Action Words (AW), Motor Imagery (MI) and Motor Observation (MO) across four feature sets (band power, ERP, combined, Riemannian). Top: rest vs. task (arm and leg pooled); bottom: arm vs. leg. Grey dashed line, nominal accuracy of *p* = 0.5; red dashed line, adjusted chance level (*≈* 0.61 rest-vs-task, *≈* 0.66 arm-vs-leg; upper one-sided binomial threshold, *α* = 0.05). Group accuracy was tested against the adjusted level with a sign-flip permutation test. Task detection follows the MO *>* MI *>* AW order as in ERSP. Limb (arm vs. leg) is not decodable from the 8-channel montage.

For arm vs. leg, no condition or feature set approached the adjusted chance level (*∼* 0.658–0.667), with all group means staying closely around the nominal 0.5 chance level. Accuracies were situated between 0.47 and 0.54, falling below the adjusted threshold (all Wilcoxon *p <* 0.001, indicating significant underperformance relative to the adjusted chance level). Responder counts were essentially zero (0–2 participants). The best accuracy was reached in MI with combined features (0.544 *±* 0.017, *t*(24) = 2.61, *p* = 0.015 vs. nominal chance), still far below the *≈* 0.66 threshold, while AW was at or below nominal chance (ERP: 0.467 *±* 0.014, *t*(26) = *−*2.32, *p* = 0.029 vs. nominal chance). The effector could therefore not be reliably decoded offline in any paradigm, consistent with the largely null arm-versus-leg ERP contrast and with the mu-power differences being condition-level rather than effector-discriminative.

### Online over-time prediction

To assess real-time generalisation, the best offline model for each participant and condition was applied to the online run with a sliding window (2.2 s, 0.25 s steps) across the trial. For rest-vs-task the proportion of windows classified as “task” index *P* (task) provided a continuous readout of task engagement, and for arm-vs-leg the accuracy was tracked over time (Fig 8). Because the online AW and MO runs contained unseen stimuli (the withheld *Clap* and *Kick* actions, present in 6/10 online trials) alongside previously seen items, each was split into Seen and New to provide a direct generalisation test; all MI trials served as the Seen reference.

**Fig 8.**
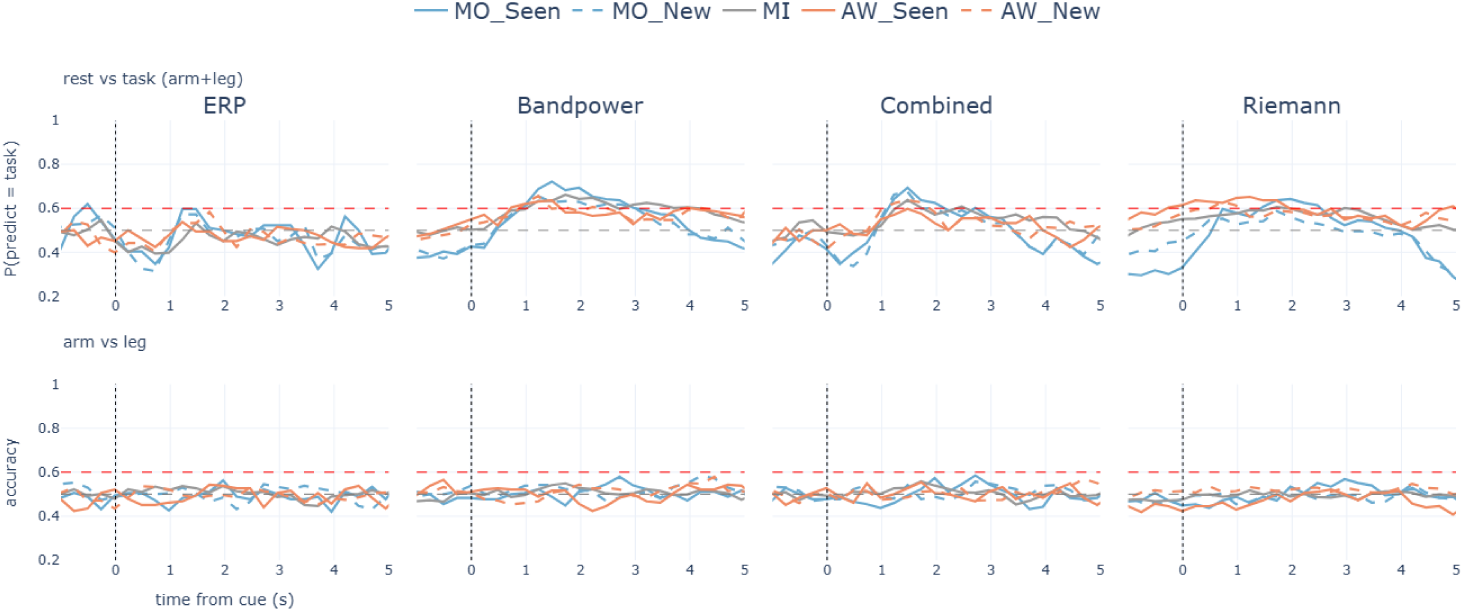
Over-time online decoding. Group-mean *P* (task) for rest-vs-task (top) and accuracy for arm-vs-leg (bottom) across the trial, for four feature sets (ERP, band power, combined, Riemannian). Curves: MO Seen and MO New (solid/dashed blue), MI (grey), AW Seen and AW New (solid/dashed orange). *t* = 0 is the task onset. Seen = stimuli present in offline training; New = withheld *Clap*/*Kick* generalisation stimuli. Offline-trained decoders transferred to the online session, producing sustained above-chance task detection after the cue. AW and MO decoded unseen stimuli as well as the trained ones, demonstrating over-time generalisation.

To evaluate the temporal dynamics, significance was assessed against the subject-level sign-flip permutation null band. For rest-vs-task, *P* (task) rose above the permutation null band shortly after cue onset and remained significant for a sustained period in the spectral (band-power), combined and Riemannian feature sets, across every condition and for both Seen and New stimuli. With band-power features the significant window began at *≈* 250–730 ms and extended for 1–3.5 s (MI 728–4200 ms; MO Seen 480–3952 ms; MO New 480–4200 ms; AW New 232–2712 ms; AW Seen 728–1472 ms), with peak *P* (task) of 0.64–0.72 at *≈* 1.2–2.0 s (highest for MO Seen, 0.72); the combined and Riemannian sets showed the same pattern over comparable windows. ERP-only features produced no sustained significant window in any condition (isolated single windows or none). To confirm the overall statistical robustness of these temporal clusters, the continuous predictions were averaged across the predefined active task window (0.5 to 2.5 s) and subjected to a one-sample *t*-test against the 0.5 nominal chance level. This analysis confirmed highly significant overall task detection using band-power features for MI (0.629 *±* 0.042; *t*(21) = 3.09, *p* = .006), MO Seen (0.657 *±* 0.052; *t*(21) = 3.03, *p* = .006), and AW Seen (0.599 *±* 0.040; *t*(22) = +2.48, *p* = .021).

Critically, the New-stimulus curves reached significance as robustly as the Seen curves: the withheld *Clap*/*Kick* items yielded an earlier and longer significant window (232–2712 ms) than the Seen items (728–1472 ms), confirming that the decoders generalised to unseen stimuli rather than over-fitting specific words (AW band power: 0.605 *±* 0.051, *t*(22) = 2.56, *p* = .018) or videos (MO band power: 0.619 *±* 0.052, *t*(21) = 2.30, *p* = .032). For arm vs. leg, no condition or feature set produced a sustained cluster exceeding the null band: only isolated single windows appeared (e.g. MI combined 1720–1968 ms; MO Seen combined at 2712 and 3952 ms), predominantly reflecting a random fluctuation behavior near 0.50. Task-window average corroborated this null result, with accuracies remaining strictly at the 0.50 baseline level (for example, MO Seen band power: 0.506 *±* 0.023, *p* = .810; AW New combined: 0.50 *±* 0.016, *p* = .978), and responder counts at or near zero. Effector information was therefore not reliably decodable online in any paradigm, consistent with the offline arm-vs-leg null result.

The per-subject over-time maps (S3 Fig and S4 Fig) show that these group trends rest on substantial inter-individual heterogeneity: sustained above-chance blocks were most frequent and temporally stable for MO Seen and MI, present but sparser for AW Seen, and weakest for the ERP feature set. Meanwhile a subset of participants remained near chance throughout, consistent with the responder heterogeneity seen offline.

### Subjective Measures — NASA-TLX, VMIQ, and usability questionnaire

The VMIQ-2 (higher scores denote more vivid imagery) revealed that the three imagery dimensions did not differ in vividness: external-visual, internal-visual and kinaesthetic scores were statistically comparable (all Bonferroni-corrected *p > .*07; external vs. internal *p*_corr_ = .074, external vs. kinaesthetic *p*_corr_ = 1.0, internal vs. kinaesthetic *p*_corr_ = .150), indicating a balanced imagery profile with no dominant modality. Relating these scores to the objective measures (Spearman correlations, Benjamini–Hochberg FDR within each objective measure), a single association survived correction: during Motor Imagery, more vivid imagery predicted a stronger mu desynchronisation at the lateral motor electrode C4, an effect that was strongest for the kinaesthetic dimension (*ρ* = *−*0.68, *p*_FDR_ = .001) and the VMIQ-2 total score (*ρ* = *−*0.68, *p*_FDR_ = .001), and also present for the external- and internal-visual dimensions (*ρ* = *−*0.56 and *−*0.57, *p*_FDR_ = .017; negative *ρ* denotes greater ERD with more vivid imagery). This coupling was specific to MI and to the oscillatory response; the remaining objective measures showed no significant associations with any VMIQ-2 dimension (all *p*_FDR_ *> .*05). Thus, imagery vividness modulated the sensorimotor rhythm only when participants actively imagined the movement, with no comparable relationship for action-word reading or motor observation.

On the other hand, the NASA-TLX (Fig 9) shows that workload differed across conditions on four of the six subscales and on the composite score, and in every case the effect was driven by Motor Imagery being the most demanding paradigm. Mental Demand showed the largest effect (Friedman *χ*^2^(2) = 26.0, *W* = 0.465, *p < .*001), with MI rated substantially higher (66.9) than both AW (45.5; *Z* = *−*3.62, *r* = 0.72, *p*_corr_ = .0008) and MO (43.6; *Z* = *−*3.94, *r* = 0.76, *p*_corr_ = .0002), which did not differ. The same pattern held for the composite Weighted Workload (*χ*^2^(2) = 16.97, *W* = 0.303, *p < .*0002; MI 60.4 vs. AW 52.2, *Z* = *−*3.24, *r* = 0.62, *p*_corr_ = .004; vs. MO 48.4, *Z* = *−*3.78, *r* = 0.71, *p*_corr_ *< .*001) and for Effort (*χ*^2^(2) = 8.92, *W* = 0.159, *p* = .0116), where MI (60.0) exceeded MO (48.6; *Z* = *−*2.48, *r* = 0.54, *p*_corr_ = .037) with a non-significant trend over AW (*p*_corr_ = .066). Frustration also differed (*χ*^2^(2) = 13.29, *W* = 0.237, *p* = .0013), but here the effect was carried by MO being the least frustrating condition (23.6), significantly below both MI (35.5; *Z* = *−*3.33, *r* = 0.79, *p*_corr_ = .002) and AW (33.8; *Z* = *−*2.67, *r* = 0.77, *p*_corr_ = .022). Physical Demand, Temporal Demand and Performance did not differ across conditions (all *p > .*12). Thus, MI imposed the highest cognitive load, MO the lowest affective cost, and AW sat between the two. No single correlation was found between NASA-TLX dimensions and the objective measures (all *p*_FDR_ *> .*05).

**Fig 9.**
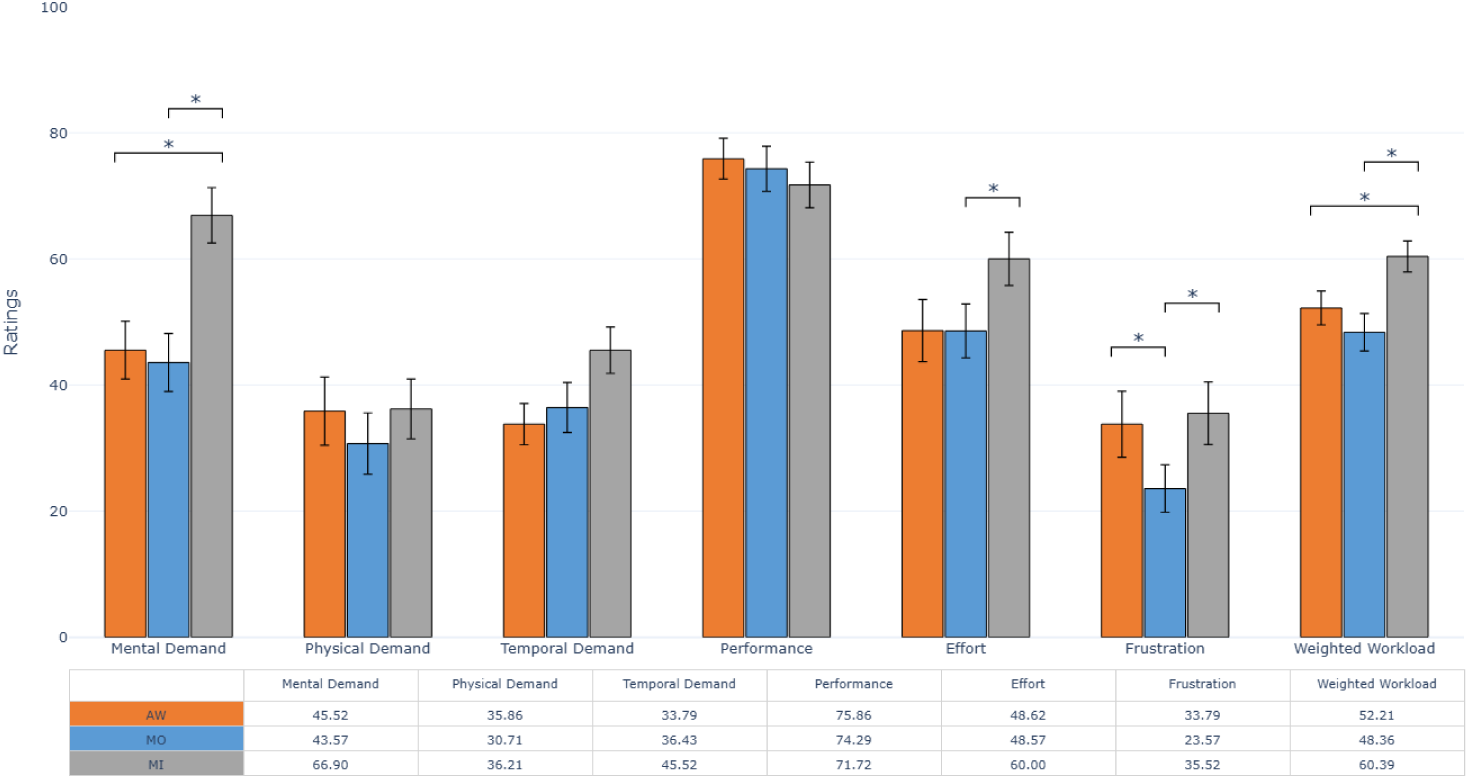
**Perceived workload (NASA-TLX) by condition**. Mean (*±*SEM) NASA-TLX ratings for Action Words (AW; orange), Motor Observation (MO; blue) and Motor Imagery (MI; grey) across the six subscales (Mental Demand, Physical Demand, Temporal Demand, Performance, Effort, Frustration) and the composite Weighted Workload; group means are listed in the table beneath. Ratings are on a 0–100 scale. Asterisks denote significant pairwise differences (Friedman test with Bonferroni-corrected Wilcoxon signed-rank post-hoc, *p <* 0.05): Mental Demand (MI *>* AW, MI *>* MO), Effort (MI *>* MO), Frustration (MI *>* MO, AW *>* MO) and Weighted Workload (MI *>* AW, MI *>* MO). Motor Imagery imposed the highest workload and Motor Observation the lowest frustration.

Finally, Fig 10 shows that usability responses departed significantly from chance for eight of the ten items (all *p*_FDR_ *< .*05). Motor Imagery dominated every effort-related item: it was selected as the most difficult or laborious (24/26; *χ*^2^(2) = 40.69, *V* = 0.89, *p < .*001), the most mentally demanding (23/26; *χ*^2^(2) = 35.62, *V* = 0.83, *p < .*001), the one that kept participants busiest or most anxious (20/26; *χ*^2^(2) = 22.23, *V* = 0.65, *p < .*001), the longest to learn (18/26; *χ*^2^(2) = 16.00, *V* = 0.56, *p < .*001), and the most physically demanding and most discouraging (15/26 each; *χ*^2^(2) = 7.46, *V* = 0.38, *p* = .030). Conversely, Action Words was judged the easiest and most successful: it was most often chosen as the condition overcome with the greatest success (16/26; *χ*^2^(2) = 11.38, *V* = 0.47, *p* = .007) and, tied with Motor Observation, the most effective and fluid (12/26 each; *χ*^2^(2) = 7.69, *V* = 0.39, *p* = .030). Two items showed no reliable preference: convenience of use was split evenly across paradigms (*χ*^2^(2) = 0.5, *p* = .76), and although Motor Imagery received the most “liked most” votes (14/26), this did not reach significance (*χ*^2^(2) = 5.2, *p* = .076). Overall, participants consistently rated MI as the most effortful paradigm and AW as the most usable and successful, while their explicit preference did not significantly favour any single condition.

**Fig 10.**
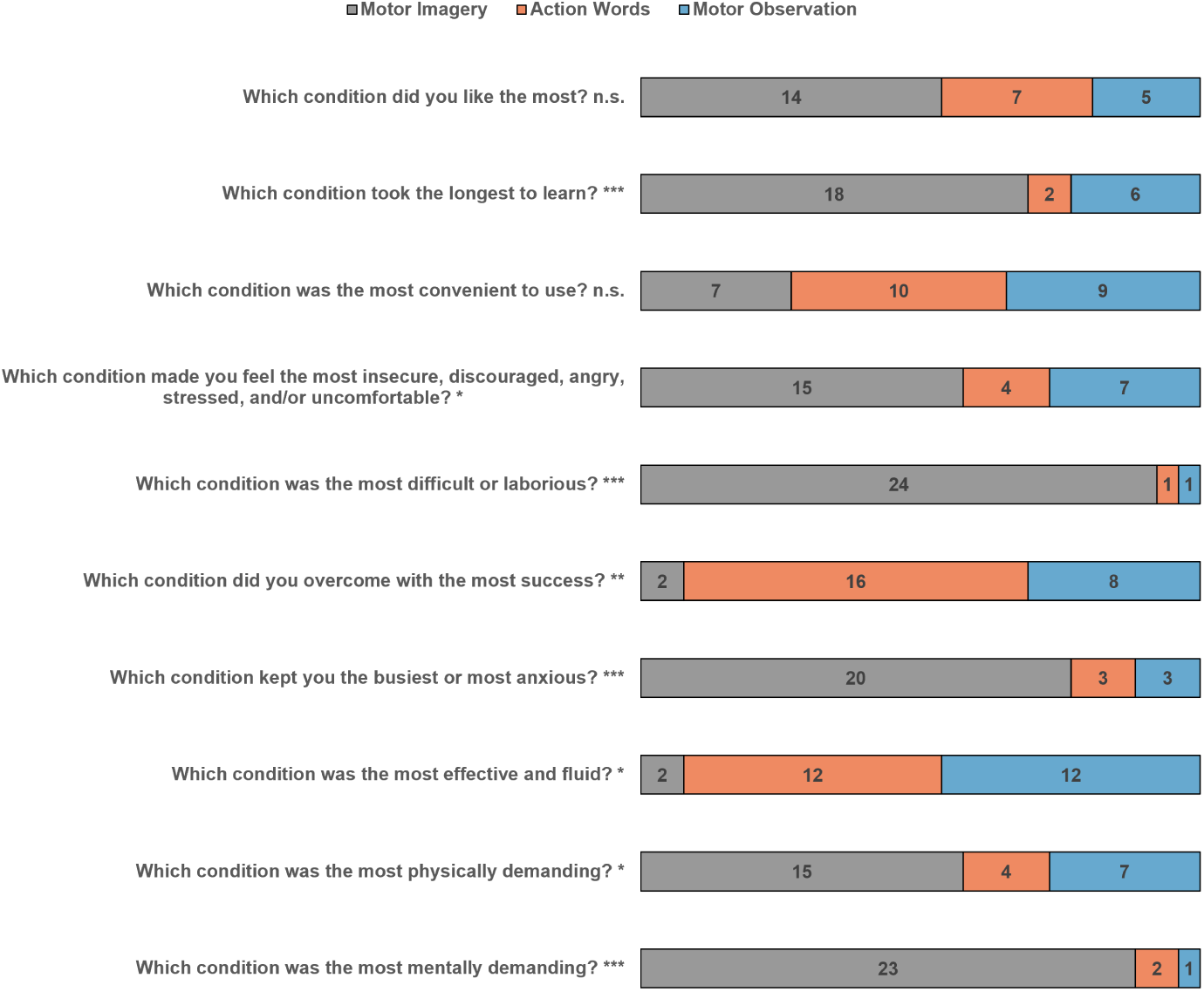
**Post-experiment usability questionnaire**. Forced-choice responses (*n* = 26) to ten usability statements, showing how many participants attributed each statement to Motor Imagery (grey), Action Words (orange) or Motor Observation (blue). Bar segments are labelled with the number of respondents (each row sums to 26). Response distributions were compared against a uniform no-preference split with a chi-square goodness-of-fit test (df = 2); eight of the ten items departed significantly from chance (*p*_FDR_ *<* 0.05), with Motor Imagery selected as the most effortful, difficult and demanding paradigm and Action Words as the most successfully performed and effective. Convenience of use and overall preference did not differ significantly across conditions. * *p <* 0.05, ** *p <* 0.01, *** *p <* 0.001 (chi-square goodness-of-fit vs. uniform, Benjamini–Hochberg FDR-corrected). MI was consistently chosen as the most difficult and demanding paradigm, whereas AW was judged the most successful and, along with MO, the most effective and fluid, indicating a clear user preference for the ease of AW.

## Discussion

The present study aimed to evaluate Action Words (AW) as a control strategy under a BCI scenario by benchmarking their electrophysiological, decoding and subjective signatures against the two established motor paradigms, Motor Imagery (MI) and Motor Observation (MO). The overall picture is coherent across analyses: all three paradigms recruit the sensorimotor system, but they do so with different strength, in different feature domains and at different cognitive cost. MO produced the strongest oscillatory and evoked responses and the only decoding that reliably surpassed the adjusted chance level; MI engaged a genuine, vividness-dependent sensorimotor rhythm at intermediate strength; and AW elicited the weakest sensorimotor signature, indistinguishable from MI in the evoked domain; yet it was generalisable to novel stimuli online and obtained the lowest subjective workload. We discuss each finding in turn.

### Frequency domain

The ERSP analysis confirmed that all three paradigms elicit the canonical sensorimotor mu/beta ERD [38, 39], with a consistent ordering (MO *>* MI *>* AW) in magnitude and spatial extent. Critically, AW produced mu/beta desynchronisation over C3/Cz/C4 (although weaker than MO and MI). This observation directly supports the embodied-semantics account whereby comprehending action-related language automatically recruits somatotopic motor circuits [25, 28, 43]. It mirrors, in a single-trial BCI context, the action-language ERD reported by Moreno et al. [46] and the alpha/beta suppression to hand verbs described by Niccolai et al. [70] and van Elk et al. [71]. Our finding also fits with the graded motor sensitivity that Schaller et al. [48] observed even for abstract action language. Importantly, AW did not exceed the ERD suppression presented in MI. We argued that the semantic route engages the sensorimotor system more weakly than deliberate kinaesthetic imagery, a point we return to below. The effector split (arm/leg) reproduced the same patterns over condition and topography without a clear divergence (see S1 Fig and S2 Fig); this absence of a clean somatotopic dissociation could be related to the bilateral nature of the tasks. All paradigms recruit both leg and arm cortical areas because videos (MO) include involuntary arm and leg movements; MI strategy lacks a strict cortical limb distinction and often overlaps the effector neural representations [72]; and AW meaning involves a great variability of body actions creating similar sensorimotor activation [43]. Moreover, the current 8-channel EEG montage does not allow us to precisely study the somatotopic activation and its location caused by the limbs.

To expand the effector-wise effect, the spectra were parameterised with FOOOF/specparam [62] to dissociate periodic oscillations from the aperiodic 1*/f* background, restricting the fit to a range that avoids the low-frequency plateau and harmonic contamination [63]. This step was motivated by evidence that, over sensorimotor cortex, apparent mu suppression can be conflated with or masked by uncontrolled aperiodic activity, whereas the genuine motor mu rhythm is robust to aperiodic removal [73]. In our data, the aperiodic exponent and offset did not differ across conditions, indicating that the paradigms are separated by genuine periodic oscillatory activity rather than by broadband shifts in the excitation-inhibition balance indexed by the 1*/f* slope. The periodic effect that survived (greater mu peak power for MI than AW at C3) confirms that motor imagery carries the strongest standing sensorimotor rhythm, consistent with its status as the reference SMR paradigm and with reports that the executed/imagined motor mu rhythm is a true oscillatory rather than aperiodic phenomenon [73]. That this contrast is periodic rather than aperiodic is methodologically important: it shows the ERD ordering reflects oscillatory engagement, not a change in the arrhythmic background.

To our knowledge, this is the first study to apply an aperiodic/periodic (FOOOF) decomposition to action-word processing and to contrast it with motor imagery and observation. The contrast localised the paradigm difference to the periodic domain: AW shared the aperiodic background of MI and MO (the 1*/f* exponent and offset were statistically indistinguishable across the three paradigms) yet carried a significantly weaker periodic mu peak than Motor Imagery (MI *≫* AW at C3), with the only aperiodic hint (a lower Cz offset for AW than MI in the arm task) confounded by low-frequency power. Thus, the whole picture is that MO produces the strongest suppression of the ongoing rhythm (relative to the baseline), whereas MI sustains the largest and genuine mu oscillation while AW presented the weakest ERD and lower periodic mu.

In other words, reading and rehearsing action words engages the sensorimotor mu rhythm genuinely but sub-maximally, relative to deliberate kinaesthetic imagery, and it does so without altering the arrhythmic background that indexes broad excitation-inhibition state. This dissociation between embodied-semantic activation and motor imagery, differing in the periodic rather than the aperiodic component, is a specific contribution of our FOOOF analysis beyond the ERSP. Given that a resolvable mu peak was present in only a subset of participants and that midline/lateral fits were variable, these periodic effects are treated as exploratory and corroborative of the ERSP, rather than as an independent claim.

### Temporal domain

The evoked-potential results provide the strongest single piece of evidence for the functional similarity of AW and MI: the two paradigms produced statistically indistinguishable ERPs at every electrode and latency, while both differed sharply from MO. AW and MI shared an early fronto-central positivity followed by a sustained potential over sensorimotor sites—the morphology expected of movement-related cortical potentials accompanying motor preparation [60]—whereas MO was dominated by a fronto-central negativity with a polarity-inverted occipital positivity, the canonical visual-evoked signature of watching the action videos. This dissociation indicates that AW recruits motor-preparatory circuitry in a manner comparable to internal simulation, consistent with the rapid, automatic motor-language cross-talk demonstrated by Boulenger et al. [49] and Santana and de Vega [74], rather than the stimulus-driven visual processing that defines MO. The exploratory late parietal (Pz) arm-versus-leg effect in AW (*≈* 424–600 ms) is particularly noteworthy: its latency and topography match a P3b/late-positive-complex, and dovetail with the 380–440 ms window in which Cervetto et al. [50] and Dalla Volta et al. [51] localise the convergence of semantic integration (N400) and motor preparation (readiness potential). This suggests that any effector distinction AW carries emerges at a lexico-semantic categorisation stage rather than in early sensorimotor cortex—an interpretation we advance cautiously, given the single unscreened channel and the possible lexical differences between the arm- and leg-related words. Consistent with this, neither AW nor MI distinguished the effector in the a-priori sensorimotor montage, and only MO did so, driven by the differing visual kinematics of the arm and leg videos.

### Offline and online classification

The offline decoding results indicate that, against the participant-specific adjusted chance level [69], only MO reliably exceeded chance (both spectral feature sets), MI reached but did not surpass it despite the largest responder rate, and AW (although clearly above the nominal 0.5) did not approach the adjusted threshold. The rest-vs-task signal was carried overwhelmingly by spectral (band-power) features, with ERP-only features being the weakest; this directly contradicts the earlier claim that adding ERP features will produce tangible decoding for AW and would outperform MI. Instead, it indicates that the reliably decodable information is oscillatory. The effector (arm vs. leg) could not be decoded in any paradigm, converging with the null arm-vs-leg ERP contrast and the condition-level (not effector-level) mu-power effects, and contrasting with compound-limb MI decoding in denser montages [75]. That AW alone underperforms relative to MI stands in apparent contrast to the strong gains reported for hybrid verb-plus-imagery [52] and speech-plus-motor paradigms [53–55]; a possible reconciliation is that those studies combined semantic processing with concurrent motor imagery or overt reading, whereas our AW isolates the semantic route, which is genuine but weaker on its own. The online over-time analysis, however, revealed AW’s key strength: applying each subject’s offline model to the online run, *P* (task) rose above the permutation null band for the spectral, combined and Riemannian features in every condition, and crucially did so for the unseen *Clap*/*Kick* stimuli as robustly as for the trained ones (Fig 8; for AW, the New-stimulus window was even earlier and longer than the Seen one). This demonstrates that the decoders captured a general, semantically grounded task-engagement signature rather than over-fitting specific words, a form of generalisation that pure stimulus-locked over-fitting cannot produce and that is essential for a scalable language-based BCI vocabulary.

### Subjective measures and brain–behaviour coupling

The subjective data could explain why AW may nonetheless be attractive despite its weaker decodability. On both the NASA-TLX and the usability questionnaire, MI was consistently the most demanding paradigm—highest mental demand, effort and composite workload, and the item most often chosen as the most difficult, mentally demanding and laborious. In contrast, AW was judged the most successfully performed and (with MO) the most effective and fluid, at a workload intermediate between MI and MO. This is consistent with the well-documented cognitive burden and “illiteracy” problem of MI-BCIs [42, 57], and positions AW as a lower-effort, more intuitive control strategy that leverages the automaticity of language. The VMIQ-2 correlations sharpen this mechanistic interpretation: imagery vividness predicted the strength of the mu ERD only during MI, and only in the oscillatory domain (strongest for the kinaesthetic subscale at C4), with no comparable relationship in AW or MO and no association with the evoked or decoding measures. This double dissociation (vividness driving MI’s rhythm but not AW’s) suggests that AW’s sensorimotor engagement is language-driven rather than contingent on the participant’s imagery ability. Our interpretation echoes Neuper et al.’s [42] finding that kinaesthetic (not visual) imagery yields focal ERD and suggests that AW may partially bypass the individual imagery-ability bottleneck that limits MI-BCIs.

### Limitations and outlook

Several constraints bound these conclusions. The eight-channel Unicorn montage, while practical, limits spatial resolution and likely underlies both the absence of a clean somatotopic arm/leg dissociation and the small subsets in which a mu peak could be parameterised, so the periodic FOOOF and the Pz effector effects are exploratory. Because CAR is applied uniformly across conditions it cannot create condition differences, only rescale shared geometry. We ran a control analysis without re-referencing and we reproduced the main ERD gradient and the decoding pattern (MO *≥* MI *≥* AW; arm-vs-leg at chance), with uniformly slightly lower accuracies. Reference-dependent amplitude measures (ERP, FOOOF peaks) shifted as expected but did not alter the conclusions. The 8-channel average reference remains a documented limitation.

The arm-vs-leg contrast was undecodable in every paradigm, indicating that effector-level control from these paradigms is not yet viable at this montage density and trial count. The single recording session prevents conclusions about training and neurofeedback learning, and the specific arm/leg action-word set may carry lexical confounds because no Spanish sensorimotor norms exist, so the Spanish items could not be matched on frequency, length or concreteness within-language. Therefore, residual lexical differences are a limitation, and the word-level results should be read as exploratory, although it sheds light on the paradigm performance in new users. Finally, AW was tested in isolation; given the hybrid gains in the literature [52, 53], combining AW with concurrent kinaesthetic imagery is a natural next step.

Overall, the convergent evidence—genuine mu/beta ERD, MI-equivalent evoked responses, online generalisation to unseen words, vividness-independent engagement and low subjective workload—supports Action Words as a valid, embodied-semantic BCI paradigm. It is currently a weaker single-trial decoder than MI or MO, but its intuitiveness, low effort and generalisation make it a promising complementary or hybrid control strategy, particularly for users for whom classical motor imagery is difficult or fatiguing.

## Conclusions

This study evaluated Action Words (AW) as a candidate BCI paradigm by benchmarking its electrophysiological, decoding and subjective signatures against Motor Imagery (MI) and Motor Observation (MO) in a single-session, 8-channel EEG experiment with 29 naive participants. The evidence converges on a consistent conclusion: reading and mentally rehearsing action words is a neurophysiologically genuine but comparatively weak route to sensorimotor engagement (at least in the current setup). AW elicited a real mu/beta desynchronisation over central electrodes, produced evoked responses statistically indistinguishable from MI (both clearly distinct from the visually driven MO), and, when decomposed spectrally, differed from MI only in the periodic domain—a smaller standing mu peak, with an unchanged aperiodic 1*/f* background—indicating that embodied-semantic activation engages the sensorimotor rhythm genuinely but sub-maximally rather than by a broadband excitation-inhibition shift.

Decoding placed these effects in perspective. Only MO reliably surpassed each participant’s adjusted chance level, MI reached but did not exceed it, and AW, though above the nominal 0.5, fell short of the stricter threshold; the reliably decodable information was oscillatory (spectral) rather than evoked, and effector-level (arm vs. leg) control was not achievable in any paradigm at this montage density. Nonetheless, AW showed two features of practical value: online, its decoder generalised to entirely unseen action words as robustly as to trained ones, demonstrating a semantically grounded rather than stimulus-locked signature; and it was obtained at markedly lower subjective workload than MI, which participants rated the most demanding and difficult paradigm. The VMIQ-2 coupling further showed that AW’s engagement is language-driven rather than contingent on imagery vividness—unlike MI, whose mu ERD scaled with kinaesthetic imagery ability—suggesting that AW may partly bypass the imagery-ability bottleneck underlying MI-BCI “illiteracy”.

Taken together, Action Words qualify as a valid, intuitive and low-effort embodied-semantic BCI paradigm, but currently a weaker single-trial decoder than motor imagery or observation. Their combination of genuine sensorimotor recruitment, online generalisation and low cognitive cost makes them most promising not as a standalone replacement for motor imagery but as a complementary or hybrid control strategy—particularly for users for whom classical motor imagery is difficult or fatiguing. Confirmatory work with higher-density montages, multi-session training, controlled word sets, multilingual and AW-plus-imagery hybrids is needed to establish their ceiling for real-world neurorehabilitation BCIs.

## Acknowledgments

The first author wants to thank the Deutscher Akademischer Austauschdienst (DAAD) for the financial support of this research under the personal grant programme “Research Stays for University Academics and Scientists, 2020–57507438”. Likewise, the first author acknowledges the feedback received during the presentation of the preliminary results in internal lab meetings (separately led by Prof. Fabien Lotte and Prof. Klaus Gramann), and in the online event “Segunda Tertulia Metodológica COLNE - Ciclo 2024”, 28 November 2024 and in the 13th MindBrainBody Symposium, 9–11 March, 2026, Berlin, Germany. All authors also thank the participants for their time and effort.

## Supporting information

**S1 Fig.**
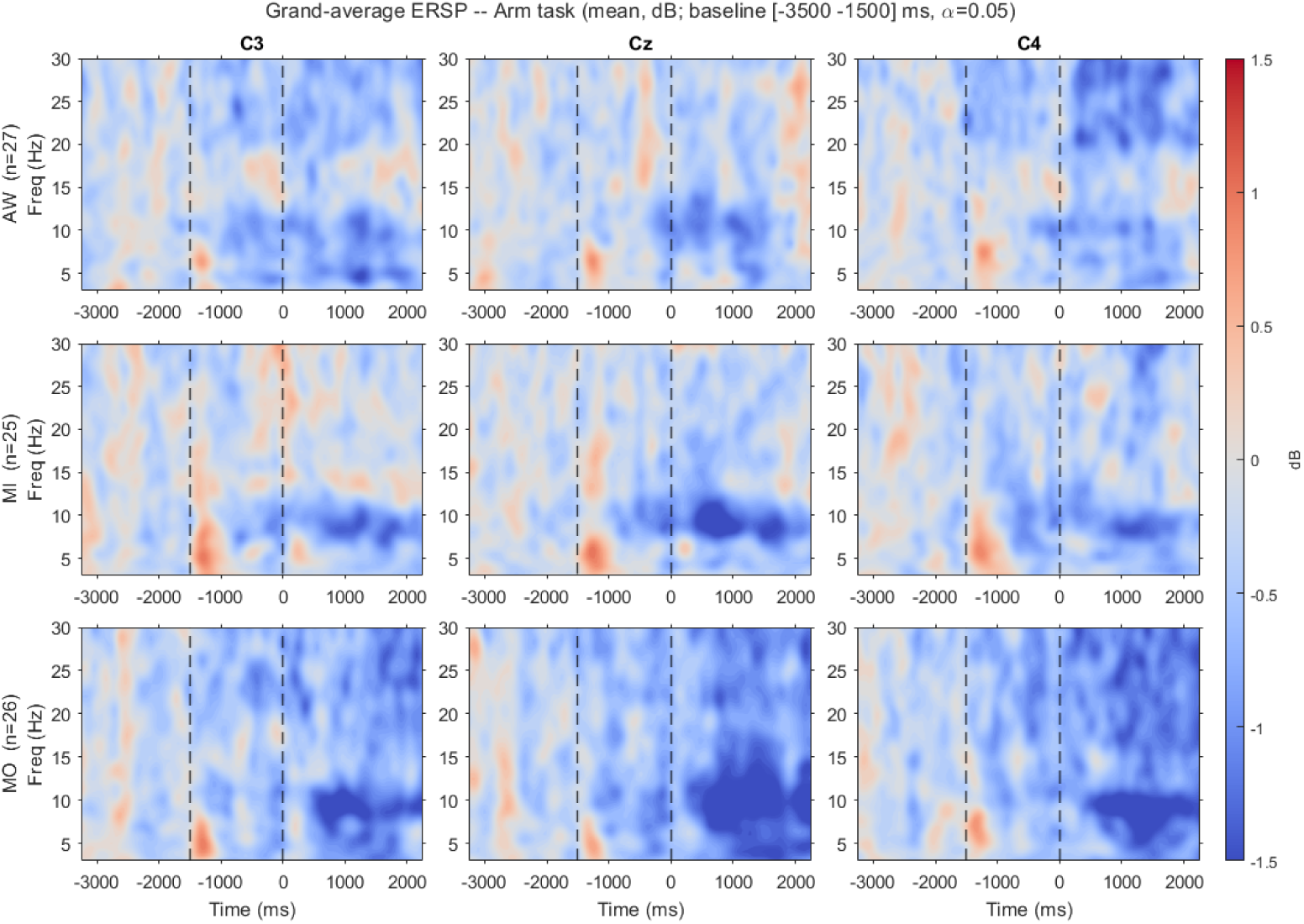
Grand-average ERSP for the arm task, by condition. Time-frequency power change (dB) relative to the resting baseline [*−*3500*, −*1500] ms, computed with newtimef (Morlet wavelets, 3–30 Hz) and averaged across participants, for the *arm* trials of Action Words (AW; *n* = 27), Motor Imagery (MI; *n* = 26) and Motor Observation (MO; *n* = 26) (rows) at C3, Cz and C4 (columns). Blue denotes desynchronisation (ERD; power decrease) and red synchronisation (ERS; power increase). The right dashed vertical line marks cue onset (0 ms) and the left dashed line the end of the resting baseline (*−*1500 ms). The condition ordering (MO *>* MI *>* AW) and mu/beta ERD topography reproduce those of the pooled analysis (main-text Fig 3) without a qualitative arm-versus-leg divergence.

**S2 Fig.**
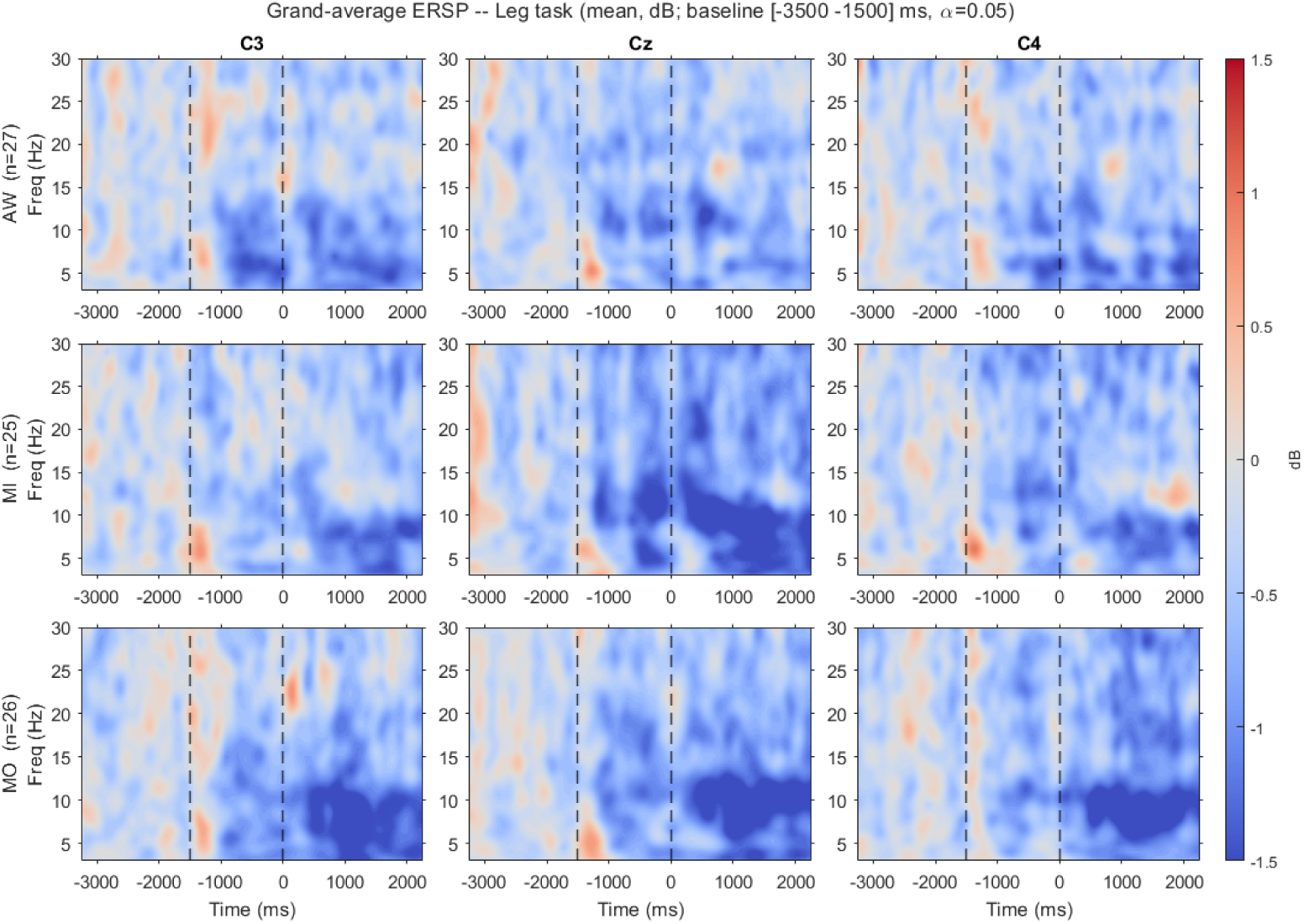
Grand-average ERSP for the leg task, by condition. As in S1 Fig, for the *leg* trials of AW (*n* = 27), MI (*n* = 25) and MO (*n* = 26) at C3, Cz and C4. Power change (dB) is relative to the resting baseline [*−*3500*, −*1500] ms; blue = ERD, red = ERS; dashed lines mark the end of the resting baseline (*−*1500 ms) and cue onset (0 ms). The leg task reproduces the same condition ordering (MO *>* MI *>* AW) and mu/beta ERD pattern, with the desynchronisation somewhat more pronounced at the midline (Cz), consistent with the medial cortical representation of the lower limb.

**S3 Fig.**
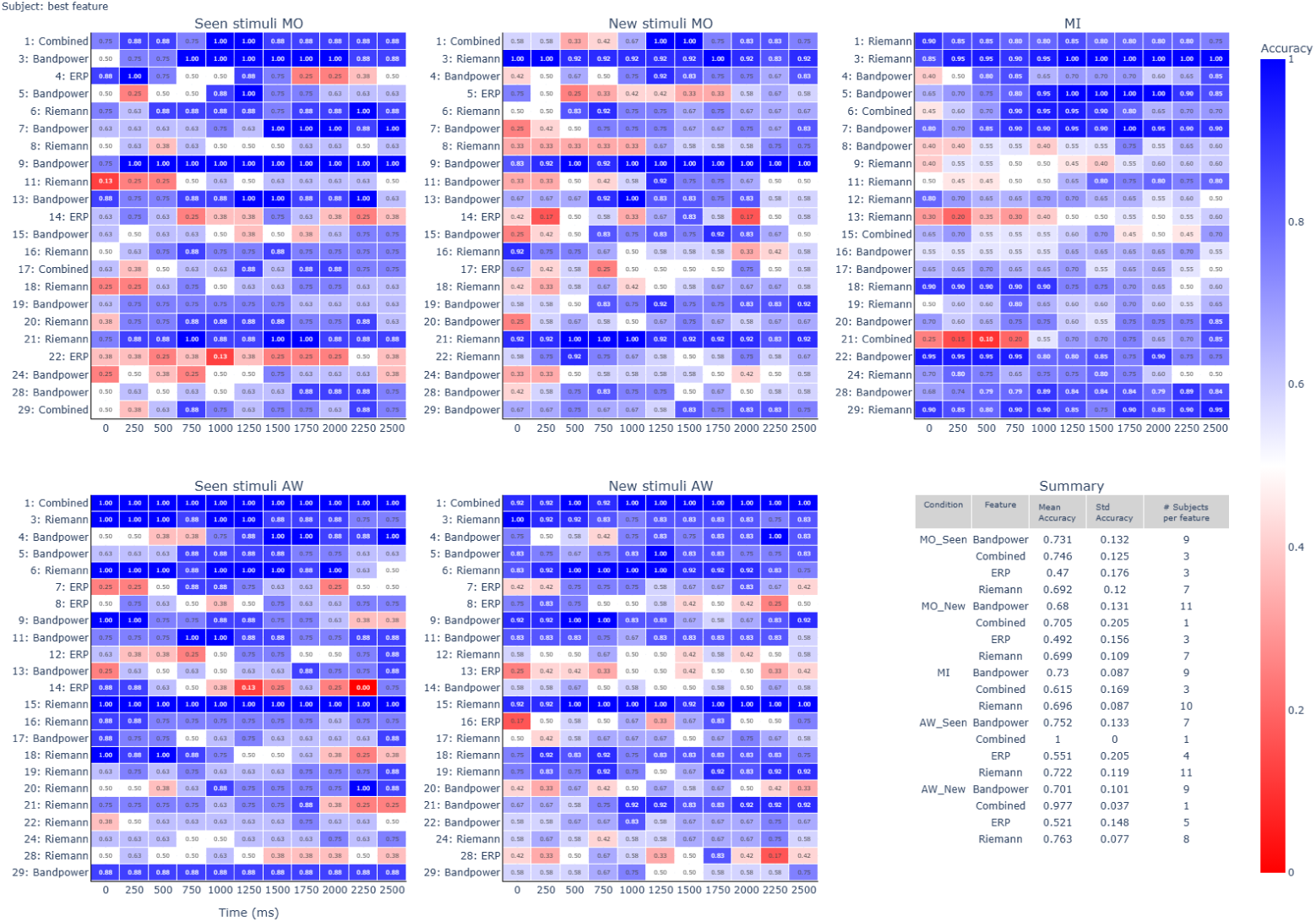
Per-subject over-time decoding for rest-vs-task. Window-wise online accuracy for the rest-vs-task contrast, for each participant (rows; the best offline feature set is indicated per row) and condition: Seen-stimuli MO, New-stimuli MO, MI, Seen-stimuli AW and New-stimuli AW. The x-axis is time from cue onset (0–2500 ms); the colour scale runs from red (below chance) through white (chance, 0.5) to blue (above chance). Seen = stimuli present in offline training; New = withheld *Clap*/*Kick* generalisation stimuli. The summary table (bottom right) gives the mean *±* SD accuracy and the number of participants for whom each feature set was the best offline model. Sustained above-chance (blue) blocks were most frequent and temporally stable for MO Seen and MI, present but sparser for AW Seen and AW New, and weakest for the ERP feature set, illustrating the inter-individual heterogeneity underlying the group over-time curves (main-text Fig 8).

**S4 Fig.**
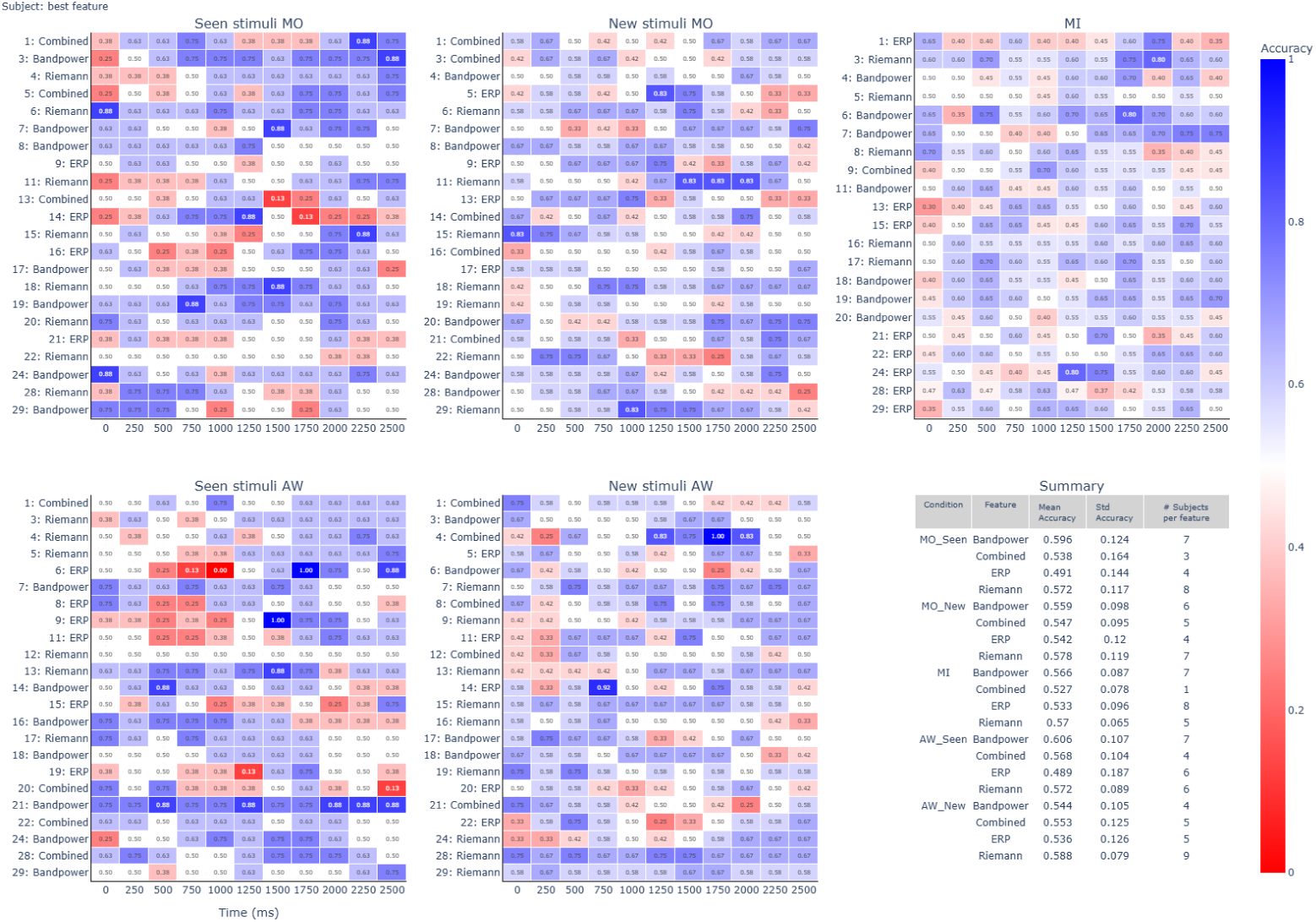
Per-subject over-time decoding for arm-vs-leg. As in S3 Fig, for the arm-vs-leg contrast. Window-wise online accuracy per participant (rows; best offline feature set indicated) and condition (Seen/New MO, MI, Seen/New AW) across 0–2500 ms; red = below chance, white = chance (0.5), blue = above chance. In contrast to the rest-vs-task maps, accuracies fluctuate around chance throughout, with no sustained above-chance blocks in any condition or feature set, confirming at the single-subject level that the effector (arm vs. leg) was not reliably decodable online. The summary table gives the mean *±* SD accuracy and the number of participants per best feature set.

**S1 Table.** Linguistic properties of the action-word stimuli. For each of the ten action verbs, the table lists the English and Spanish forms, the associated effector (arm or leg), the lexical log-frequency in each language (Log_freq; log_10_ occurrences per million, from subtitle-based corpora), and the number of syllables (with letter count in parentheses) in English and Spanish. Five verbs denote leg actions and five denote arm actions. *Kick* /*Patear* and *Clap*/*Aplaudir* (one per effector) were withheld from offline training and used only in the online session as the “New” generalisation stimuli. The verbs were selected to be comparable in frequency and length across effectors and languages; residual lexical differences (e.g. frequency and syllable count) are acknowledged as a possible confound for the effector-wise (arm vs. leg) contrasts.

| Word_En | Word_Sp | AW_limb | Log_freq_En | Log_freq_Sp | Sylls_En (letters) | Sylls_Sp (letters) |
|---|---|---|---|---|---|---|
| JUMP | SALTAR | Leg | 4.629 | 4.438 | 1 (4) | 2 (6) |
| KICK | PATEAR | Leg | 4.514 | 3.595 | 1 (4) | 3 (6) |
| MARCH | MARCHAR | Leg | 4.960 | 4.235 | 1 (5) | 2 (7) |
| SIT | SENTAR | Leg | 5.036 | 4.627 | 1 (3) | 2 (6) |
| WALK | CAMINAR | Leg | 5.089 | 4.858 | 1 (4) | 3 (7) |
| CLAP | APLAUDIR | Arm | 3.391 | 3.777 | 1 (4) | 3 (8) |
| CONNECT | CONECTAR | Arm | 4.368 | 4.740 | 2 (7) | 3 (8) |
| CUT | CORTAR | Arm | 5.279 | 4.639 | 1 (3) | 2 (6) |
| THROW | LANZAR | Arm | 4.787 | 4.718 | 1 (4) | 2 (6) |
| WRITE | ESCRIBIR | Arm | 5.061 | 5.424 | 1 (4) | 3 (8) |

